# Encoding collective computational functions in protein sequences

**DOI:** 10.64898/2026.12.17.774724

**Authors:** Egor S. Korenkov, Arkadiy A. Pavlov, Maxim P. Nikitin

## Abstract

Amino acid sequences encode the molecular properties of individual proteins, while many biological functions, including information processing, emerge collectively from protein interaction networks. The discovery of molecular commutation^1–3^ revealed a general mechanism by which complex computations can emerge from reversible all-to-all molecular interactions, as demonstrated experimentally using DNA and RNA. Although this mechanism is not restricted to nucleic acids, whether and how prescribed computational functions of protein networks can be encoded in specific amino acid sequences has remained unclear. Here, we show in silico that molecular commutation enables complex, programmable nonlinear computations to be encoded in the amino acid sequences of interacting proteins. Using short coiled-coil peptides as a model system, we demonstrate that even such structurally simple proteins can implement the entire repertoire of 16 two-input Boolean functions, including the linearly inseparable XOR and XNOR functions, while retaining the same input and output peptide sequences. Moving beyond Boolean logic to the continuously varying signals characteristic of biological systems, we find peptide networks that can respond selectively to combinations of input concentrations, with nonlinear decision boundaries that closely match nearly any prescribed geometry (e.g., circular and parabolic). We further extend this approach to a considerably more intricate geometry of two nested decision boundaries separating three regions, achieving 83.9% test accuracy on the Banana benchmark dataset, close to the 85.7% reached by the target decision geometry itself. Remarkably, each of these networks comprises no more than eight peptides of 24-35 residues. These findings suggest that protein sequences may encode not only the molecular properties of individual proteins but also complex information-processing functions that emerge collectively from their interactions.

## Introduction

Biocomputing provides a framework both for engineering molecular systems that process information and for understanding how living organisms integrate molecular signals. Protein-based biocomputing is of particular interest because protein interaction networks underlie many cellular signaling processes. Examples of information processing in natural protein networks include combinatorial signal perception and ligand competition in signaling systems of the transforming growth factor-β (TGF-β) superfamily, including the bone morphogenetic protein (BMP) pathway^4–7^, as well as protein sequestration in networks of dimerizing transcription factors^8^. Earlier theoretical studies have also explored how concentration perturbations propagate through protein-binding networks^9^ and how network topology shapes protein abundances and binding affinities during evolution^10^. Numerous synthetic systems have likewise been developed, including intracellular protein-based signaling and logic circuits^11–15^, logic-gated recognition of cell-surface antigens^16,17^, and biocomputing nanostructures^18,19^.

Boolean logic provides a convenient starting point for engineering molecular decision-making, but in living systems, the concentrations of signaling molecules vary continuously. A molecular network must therefore often distinguish between combinations of input concentrations rather than simply detect the presence or absence of its inputs. In computational terms, this amounts to partitioning the space of input concentrations into regions corresponding to distinct responses. Of particular interest are nonlinear decision boundaries, for which the desired classes cannot be separated by a single linear boundary. Such classification has been achieved in DNA-based systems using enzymatic neural networks^20^, enzyme-free strand-displacement circuits implementing decision trees^21^, and in protein-based systems using synthetic neural networks that combine reversible binding with proteolysis^11^. However, while these studies illustrate the remarkable computational capabilities of specific molecular systems, their reliance on specialized functionalities, such as catalysis or allosteric switching, leaves open the question of whether nonlinear decision-making can arise as a general property of molecular interaction networks.

In our 2023 study^1^, we demonstrated the principle of molecular commutation: complex computations can be performed by molecular ensembles solely through reversible all-to-all association and dissociation reactions governed by the law of mass action. To illustrate this general principle, we used DNA as one of many possible molecular substrates to implement logic gates with up to 572 inputs, a four-bit square-root calculator and predefined continuous input–output relationships (e.g., y = sin(x)). Subsequent studies have extended this principle to molecular computation within natural networks of endogenous microRNAs^22^, implementations of molecular neural networks and machine learning^23–25^, as well as signaling that is independent of, or programmably dependent on, temperature and ionic strength^3^. Later, in 2025 this information processing principle was partially reiterated and termed *competitive dimerization network computations* by other authors^26^.

Here, we show in silico that molecular commutation enables the encoding of complex collective computational functions in the amino acid sequences of interacting proteins. As a model system, we use short coiled-coil-forming peptides. Coiled coils are well-characterized structural motifs^27,28^ whose interactions can be rationally designed^29–33^ and have already been exploited as building blocks in protein-based biocomputing^34–36^. Rather than using these motifs to couple specialized functional modules, we design peptide sequences such that the redistribution of peptides between their free and bound states implements a prescribed computational function. We show that even short peptides with no specialized biochemical functionality beyond reversible binding can collectively perform complex computations, ranging from the realization of all 16 two-input Boolean functions to nonlinear classification with predefined decision boundaries partitioning the input concentration space into multiple regions with complex shapes. Thus, complex computational functions can be encoded across a set of protein sequences and realized collectively through their reversible interactions.

## Results

### From individual protein design to collective computational function

Whereas conventional single-protein design seeks amino acid sequences that confer a desired structure or function on an individual protein, here we sought to design a set of protein sequences for a prescribed computational function of the entire molecular ensemble (Fig. 1A). In molecular commutation, this collective function depends on both the concentrations of the interacting proteins and their sequence-dependent binding affinities. Thus, rather than optimizing proteins individually, we sought to optimize their sequences in the context of the computational behavior of the entire network. To this end, we first needed a means of predicting pairwise binding affinities from amino acid sequences.

**Figure 1.**
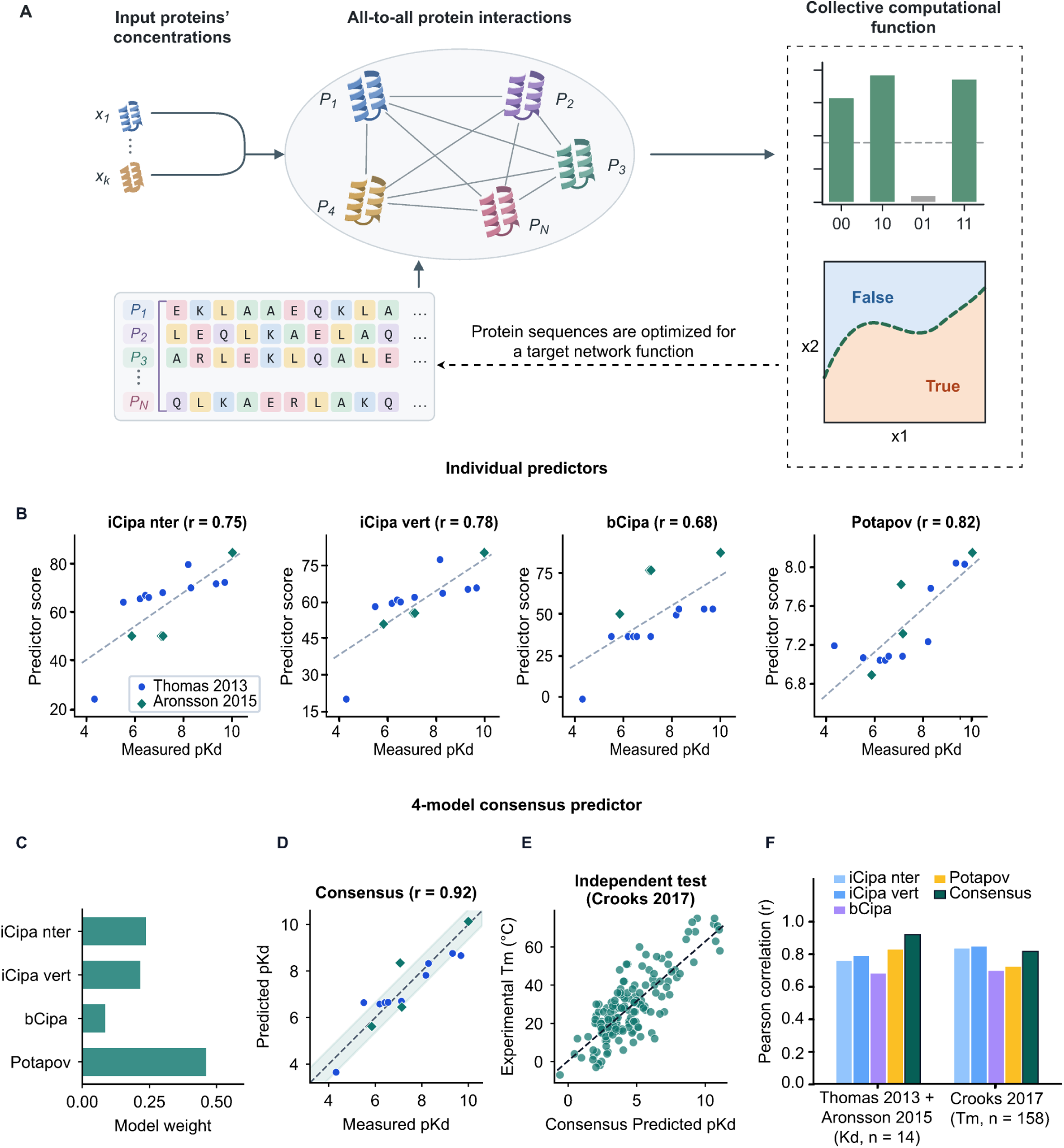
Designing computational protein networks using sequence-based affinity prediction. **(A)** Protein sequences are designed to achieve a prescribed computational function of the entire interaction network. Sequence-dependent binding affinities and component concentrations determine the collective response through molecular commutation. (B) Comparison of raw predictor scores and experimentally measured pK_d_ values for four individual prediction models (iCipa-nter, iCipa-vert, bCipa and Potapov) using dissociation constants reported by Thomas et al. and Aronsson et al. (n = 14 peptide pairs); dashed lines show linear regression fits. (C) Relative contributions (linear weights) of the individual models to the consensus predictor. (D) Comparison of measured pK_d_ values with consensus predictions obtained by leave-one-out cross-validation on the same dataset. The dashed diagonal line in (D) indicates perfect agreement between predicted and experimental values, and the shaded band shows the leave-one-out RMSE (±0.64 pK_d_ units). (E) Relationship between consensus-predicted pK_d_ values and experimentally determined melting temperatures (T_m_) for an independent dataset of 158 peptide pairs reported by Crooks et al.^38^ This comparison probes whether the predictor distinguishes relatively stronger and weaker interactions, rather than directly testing quantitative affinity estimates, since T_m_ is not uniquely determined by the dissociation constant at a given temperature. (F) Pearson correlation coefficients (r) for the individual models and the consensus predictor on the two datasets; for the consensus predictor on the dissociation constant dataset, the value is obtained by leave-one-out cross-validation.

### Affinity prediction for coiled-coil peptide networks

For DNA, sequence-based thermodynamic predictions make it possible to search large sequence spaces for oligonucleotides with desired interaction properties^1,25^. For proteins, the difficulty of predicting pairwise affinities from sequences makes such a search considerably more challenging. We therefore first sought to establish a sequence-based affinity predictor for coiled-coil peptides.

Coiled coils form when α-helices associate through a characteristic seven-residue repeat^27,28^. The heptad repeat provides a common framework for relating peptide sequences to binding affinities. Different strategies have been used to develop sequence-based predictors of coiled-coil interactions. Reinke et al. characterized 2,891 pairwise interactions among natural bZIP transcription factors^37^; these data formed the basis of the linear prediction model developed by Potapov et al.^32^. Another strategy is to obtain training data from an artificially designed sequence space. In developing iCipa, Boldridge et al. examined approximately 18,000 pairs of synthetic four-heptad peptides with a restricted amino acid repertoire at variable positions and developed improved linear scoring models^30^.

To combine the information captured by these different approaches, we constructed a consensus affinity predictor as a weighted linear combination of four models (Fig. 1C): bCipa, the Potapov model, iCipa-vert and iCipa-nter^30–32^. We fitted the weights using 14 experimentally determined dissociation constants from two published datasets^29,33^ that had not been used to train any of the individual predictors (Fig. 1D). This procedure also calibrated the dimensionless interaction scores to the dissociation constant scale, expressed as pK_d_ (the negative base-10 logarithm of the dissociation constant in molar units). On the calibration data, leave-one-out cross-validation showed that the consensus predictor achieved a Pearson correlation coefficient of 0.92 and a root-mean-square error (RMSE) of 0.64 pK_d_ units, outperforming all individual models (Pearson’s *r* = 0.68– 0.82; Fig. 1B,D,F). We used this RMSE of 0.64 pK_d_ units to estimate the affinity uncertainty in our subsequent robustness analyses of logic gates in the next sections (see Methods).

We further assessed the consensus predictor on an independent dataset of 158 peptide pairs for which melting temperatures had been measured^38^ (Fig. 1E,F). The predicted pK_d_ values correlated positively with the measured melting temperatures, suggesting that the predictor can distinguish relatively stronger and weaker interactions beyond the calibration dataset. This comparison does not, however, directly validate the quantitative affinity estimates, as the pKd value is not determined uniquely by the melting temperature alone.

### Sequence space and simple logic gates

The design of a molecular commutation network requires not only a means of predicting affinities but also a sequence space large enough to accommodate the desired combinations of affinities. Restrictive sequence rules can facilitate affinity prediction but reduce the number of candidate peptides from which a network can be assembled. The iCipa sequence space^30^, for example, comprises only 4,096 possible sequences. We adopted less restrictive sequence constraints while still favoring dimeric coiled coils.

The amino acids in the hydrophobic core largely determine whether the helices assemble into dimers or higher-order complexes^39^, while variation at other positions allows their binding affinities to be tuned. To favor dimeric coiled coils, we fixed position *d* of each heptad to leucine and restricted position *a* to patterns of isoleucine and valine with one or two internal asparagines (Fig. 2A). We primarily varied the residues at positions *e* and *g* (E, K, Q and A, depending on the charge mode), which modulate interhelical interactions, while constraining the solvent-exposed positions *b*, *c* and *f* and the overall net charge (see Methods). For four-heptad peptides, this sequence space comprises 524,288 sequences before additional filtering, comparable in size to the sequence space of 9–10-nucleotide DNA strands.

**Figure 2.**
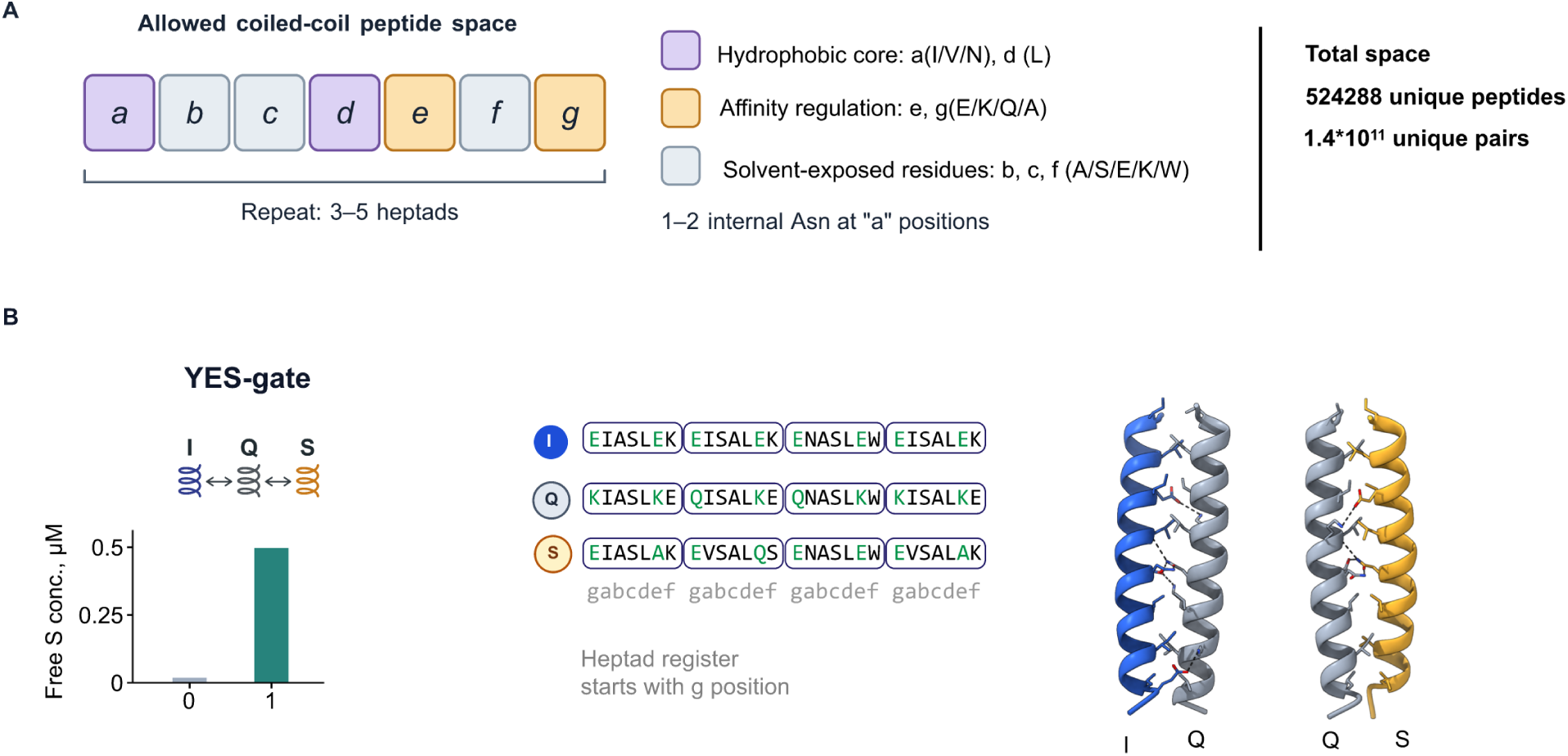
Design and in silico performance of coiled-coil peptide networks implementing Boolean logic functions. (A) Schematic representation of the sequence constraints imposed on coiled-coil peptides, indicating the permitted amino acid residues at different positions within the heptad repeat and the resulting nominal size of the sequence space. The sequence rules are detailed in Methods. (B) Interaction topology, calculated equilibrium outputs and amino acid sequences of a representative YES gate, along with structural models of the I–Q and Q–S complexes generated using Boltz-2^40^ and visualized in ChimeraX^41^.

To explore whether the diversity of binding affinities accessible within this sequence space is sufficient for molecular computation, we began by designing networks implementing elementary logic gates. In the molecular commutation framework^1^, information is encoded in the concentrations of molecular species. Here, the total concentrations of the input peptides represent the input variables, with concentrations above and below a defined input threshold encoding True and False, respectively. The logical output is determined by the equilibrium concentration of the free output peptide S: it is True if this concentration exceeds a predefined output threshold and False otherwise.

As a simple example, consider a YES gate comprising three peptides: an input I, a quencher Q and an output S. I binds strongly to Q, and Q binds strongly to S, whereas the interaction between I and S is weak. In the absence of I, Q sequesters S, keeping the free S concentration low. When I is introduced, it competes with S for Q, releasing a fraction of S and increasing the output. Thus, the presence of I can be detected through a change in the equilibrium concentration of free S, without requiring a direct interaction between I and S.

Using the consensus predictor, we identified three four-heptad peptides implementing this topology. At the predicted affinities, addition of I markedly increased the equilibrium concentration of free S, yielding well-separated output levels for the two input states (Fig. 2B).

### The complete set of two-input Boolean functions with fixed input and output peptides

In biological signaling, the identities of the signaling molecules and the downstream effector are often dictated by the process being regulated. We therefore asked whether the same input and output peptides could be connected through different sets of auxiliary peptides to implement different logical functions, so that the computation could be reprogrammed without changing the molecular identities of the signals or the readout.

To examine the range of computations possible under this constraint, we sought to design coiled-coil peptide networks implementing all 16 two-input Boolean functions with the same input peptides I_1_ and I_2_ and output peptide S (Fig. 3A).

**Figure 3.**
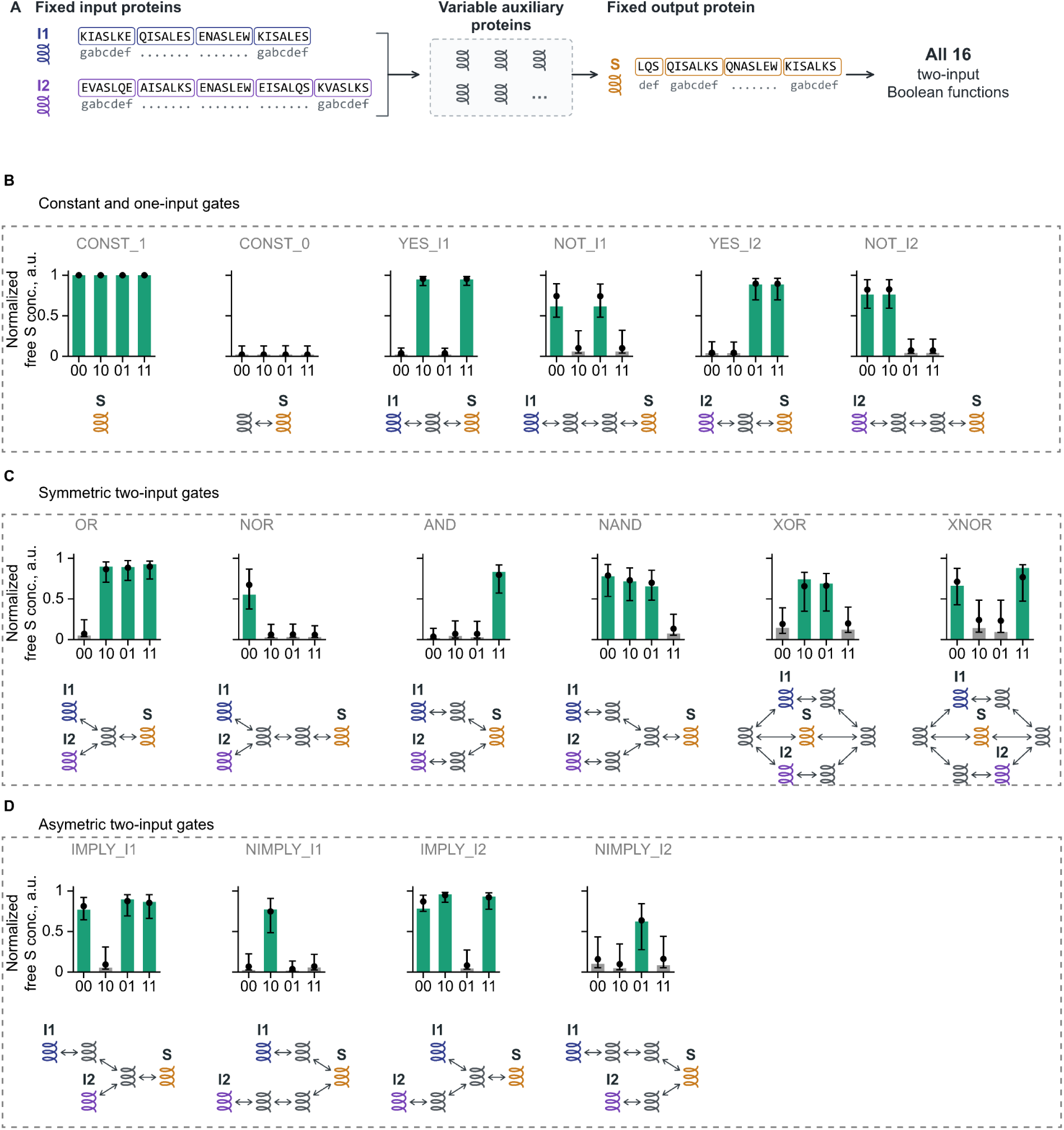
Implementation of all 16 two-input logic gates using the same input and output proteins. (A) Fixed sequences of the input and output proteins used throughout panels B–D and schematic representation of the variable auxiliary proteins. (B–D) *In silico* performance and interaction topologies of peptide networks implementing constant and single-input functions (B), symmetric two-input functions (C), and asymmetric two-input functions (D). Binary input states are specified as (I1, I2). Edges represent interactions stronger than a predefined threshold, whereas all pairwise interactions are included in the simulations. The gate outputs are shown as the equilibrium concentration of free S normalized to the total S concentration. Bars show the outputs of the optimized networks. Black markers indicate median outputs of the optimized networks subjected to perturbations in component concentrations and interaction affinities (400 Monte Carlo simulations per gate), accounting for uncertainties in predicted affinities. The concentrations were reoptimized separately for each perturbed affinity matrix. Error bars span the 10th–90th percentile range.

The target interaction topologies can be constructed rationally by combining the competitive-binding motifs underlying YES and NOT gates. For example, the five-peptide IMPLY gate (NOT I_1_ OR I_2_) combines a NOT motif for I_1_ and a YES motif for I_2_ through the same quencher Q and output S (Fig. 3D). In the absence of both inputs, the mediator M sequesters Q, leaving S predominantly free. When I_2_ is present, it competes with S for Q, resulting in a high output regardless of the presence of I_1_. By contrast, when I_1_ is present but I_2_ is absent, I_1_ sequesters M, making Q available to bind S and thereby lowering the free S concentration. Consequently, the gate returns False only for the input combination (1, 0), in the order (I_1_, I_2_).

Using an evolutionary sequence optimization algorithm in conjunction with the consensus affinity predictor, we identified sets of auxiliary peptides that implement the target interaction topologies while retaining the same input and output sequences (Fig. 3; see Methods). The designed networks comprise up to seven short peptides, each 24–35 residues in length, with all gates exhibiting robust separation between True and False output states (Fig. 3B–D). Interestingly, if direct binding between inputs is permitted, even more compact network topologies become possible, requiring only four peptides for XOR and NIMPLY and five for XNOR (Supplementary Fig. 1).

To assess whether the designed gates operate correctly and retain their computational function despite inevitable inaccuracies in affinity predictions, we performed Monte Carlo simulations (see Methods). We quantified “pass rates” -the percentage of simulations in which each gate retained its intended function under perturbations to binding affinities, with the magnitude of affinity perturbations corresponding to the characteristic prediction error of the affinity predictor (0.64 pK_d_ units). The concentrations were reoptimized separately for each perturbed affinity matrix. A gate was considered to operate correctly if it satisfied the “geometric mean criterion” (see Methods), which ensures sufficient separation between the True and False output states. Across all simulations shown in Fig. 3B–D, 99.4% of perturbed gates remained functional (Supplementary Table 1), demonstrating the high robustness of the optimized designs. This robustness is consistent with our previous finding that molecular commutation networks can tolerate substantial external perturbations, such as temperature-induced changes in binding affinities^3^.

### Programming nonlinear decision boundaries through protein binding

The logic gates described above illustrate how peptide networks can make decisions based on the presence or absence of molecular signals. In living cells, however, the concentrations of signaling molecules typically vary continuously, and the appropriate cellular response may depend on the precise combination of their concentrations rather than simply on their presence or absence. We therefore asked whether peptide networks could be designed to produce predefined patterns of activation and deactivation across a continuous range of input concentrations.

To illustrate this concept, consider a molecular network with two input peptides and one output peptide. Each possible combination of input concentrations can be represented as a point on a two-dimensional plot. For each such point, the network produces a certain equilibrium concentration of the free output peptide. Depending on whether this concentration is above or below a predefined threshold, the corresponding point is assigned to the True or False state, respectively. The line separating these two regions is referred to as the decision boundary. A particularly interesting question is whether molecular commutation enables us to prescribe the shape of this boundary, including complex nonlinear geometries, by appropriately designing the sequences and adjusting the concentrations of the participating peptides.

We adopted a two-stage design strategy, based on the gradient-based approach for molecular commutation networks described in our previous work^25^ (Fig. 4A). First, given a target decision boundary, we optimized the pairwise binding affinities and component concentrations. To facilitate subsequent sequence design, we explored different initial network topologies and selected solutions with simpler interaction graphs. Second, using the consensus predictor, we identified coiled-coil peptide sequences whose predicted affinities approximated the optimized affinity matrix, and further refined the component concentrations to compensate for deviations from the target affinities.

**Figure 4.**
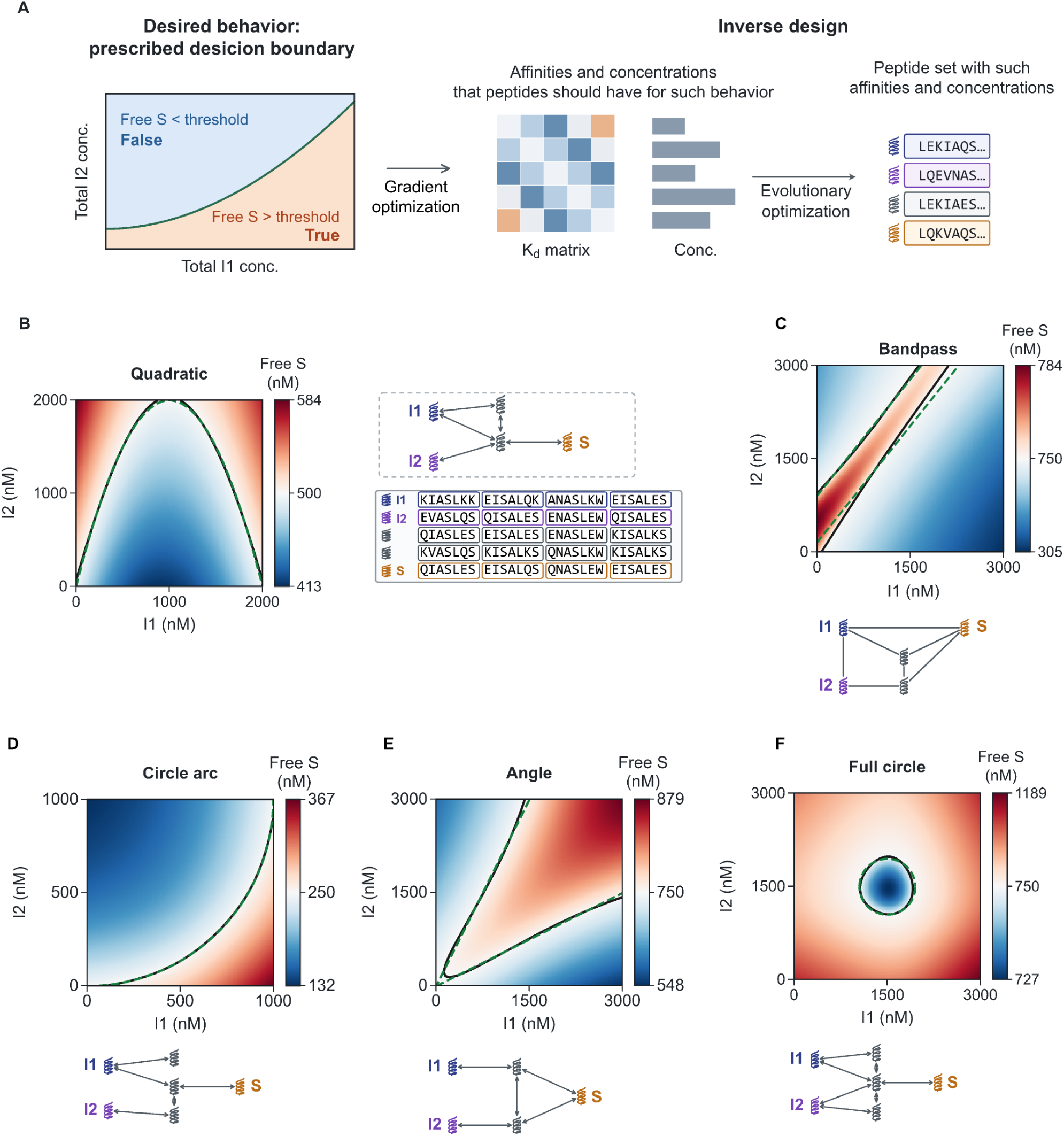
Design of peptide networks with predefined decision boundaries using a fixed output threshold. (A) Two-stage design strategy: pairwise affinities and component concentrations are optimized for a target geometry, followed by evolutionary optimization of peptide sequences to approximate the affinity matrix. (B–F) Peptide networks implementing parabolic (B), bandpass (C), circular arc (D), angular (E), and fully circular (F) decision boundaries. Solid black and dashed green contours indicate the predicted and target decision boundaries, respectively. The corresponding peptide interaction graphs are shown for each network, with arrows indicating strong pairwise interactions. Complete peptide sequences are additionally shown in (B).

We first tested five target geometries using a fixed threshold for the output peptide (Fig. 4B–F). Two networks separated the input plane along a parabola or a circular arc; the other three defined a band between parallel lines, a wedge between intersecting lines and a closed circle. In the bandpass design, increasing the concentration of one input at a fixed concentration of the other can thus switch the output on and then off again. Each network comprised only five or six four-heptad peptides. Across the five designs, the predicted and target classifications agreed at 96.8–99.7% of the points on a 121 × 121 evaluation grid, with mean contour deviations of 0.4–1.5% of the input concentration range.

To further challenge the ability of peptide networks to reproduce complex decision geometries, we turned to the synthetic Banana benchmark dataset^42,43^, in which the two classes occupy curved, partially overlapping regions. For this task, we adopted the more general winner-take-all approach (Fig. 5A): each class is associated with its own output peptide, and the predicted class is determined by which free output peptide has the highest equilibrium concentration. In this case, the decision boundary corresponds to the equality of the two output concentrations.

**Figure 5.**
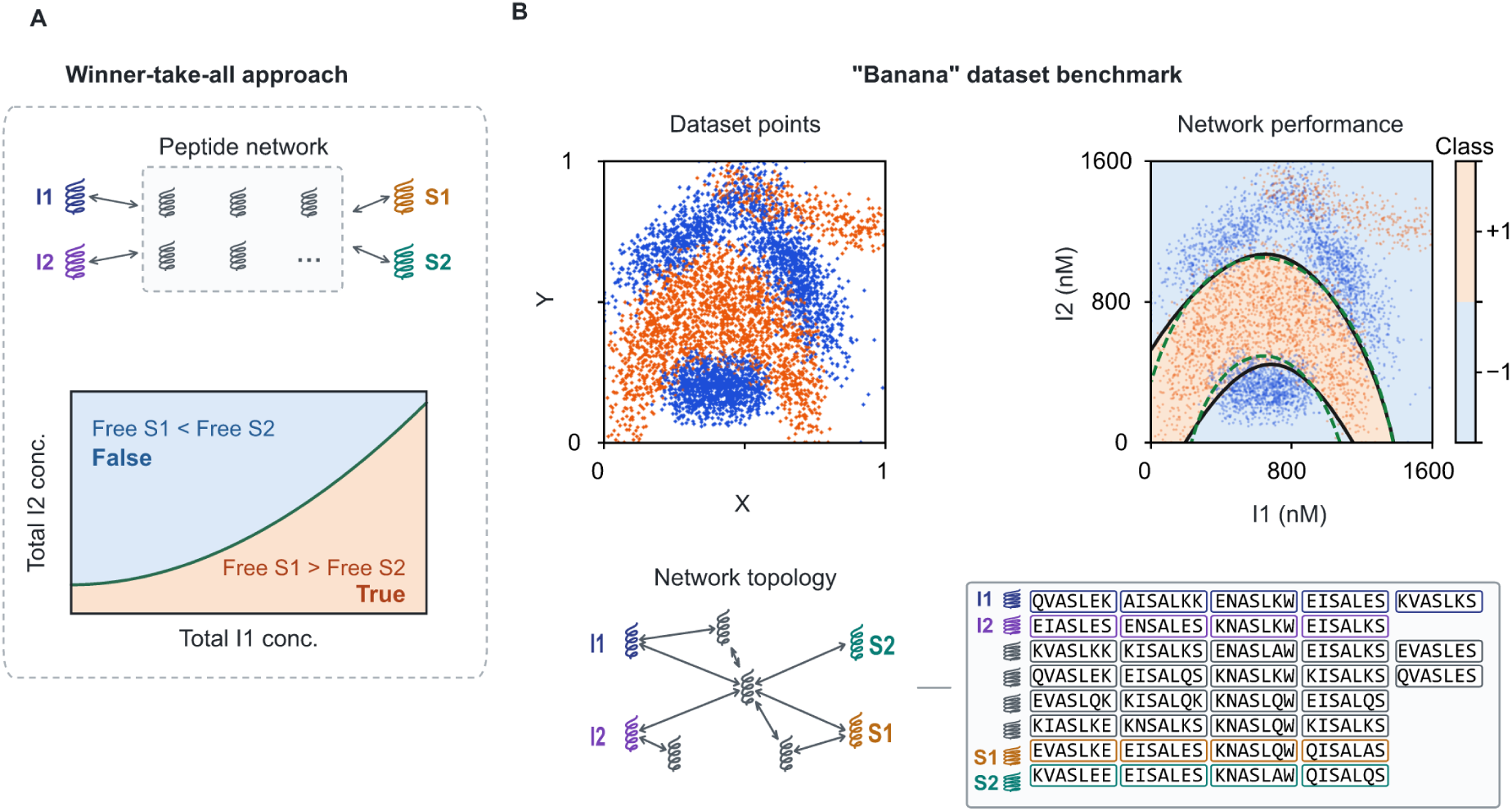
Classification of the Banana benchmark dataset using a winner-take-all peptide network. (A) Classification rule for a peptide network with two output peptides, S_1_ and S_2_. The network predicts class +1 when the free concentration of S_1_ exceeds that of S_2_ and class −1 otherwise. Their concentrations are equal on the decision boundary. (B) Classification of the Banana benchmark dataset by a designed eight-peptide network. The left plot shows the dataset in normalized feature coordinates, and the right plot shows the network predictions after mapping the features to total input concentrations of I_1_ and I_2_. Individual points are colored according to their original class labels, whereas the background colors indicate the classes predicted by the network. Solid black and dashed green contours denote the predicted and target decision boundaries, respectively. The network correctly classifies 83.9% of the 4,900 test samples. The target interaction topology and amino acid sequences of all eight peptides are shown below the plots. All pairwise interactions are included in the equilibrium calculations.

We approximated the distribution of the two classes in the training data with two nested elliptical arcs. The region between the arcs represents one class, and the inner and outer regions represent the other. We then used the arcs to label a uniform grid spanning the entire input concentration plane, including regions with few training samples. This allowed us to design the network for a prescribed geometry as in Fig. 4, using the difference between the two free output concentrations to distinguish the classes (see Methods).

The eight-peptide network reproduced the three-region classification at 97.05% of the points on a uniform 160 × 160 grid. On the 4,900 test samples from the Banana dataset, the network achieved 83.9% accuracy (Fig. 5B). For comparison, the network with optimized affinities before sequence design achieved 85.6% accuracy, and the two elliptical arcs themselves classified 85.7% of the samples correctly. These results demonstrate that complex decision geometries can be encoded in the amino acid sequences of protein networks due to the molecular commutation phenomenon.

## Discussion

An interesting aspect of our results is that such diverse computations could be encoded in a highly restricted sequence space of short, dimer-forming coiled-coil peptides. Recent advances in protein engineering suggest that the outputs of these computations need not be confined to the peptides themselves but could be coupled to a broad range of other proteins and their associated functions. For instance, Plaper et al. showed that coiled-coil-mediated allosteric regulation can activate or inhibit a diverse range of engineered target proteins, including enzymes, transcriptional regulators and receptors^35^. Coupling molecular commutation networks to such regulatory interfaces could translate complex computational responses into control over selected cellular functions, opening a route to programmable interventions in cellular processes. However, from a more fundamental perspective, it is important to recognize that, unlike the model systems considered here, nature is not restricted to coiled-coil interactions. The vast diversity of the cellular protein affinome suggests that the computational capabilities of natural protein networks may extend far beyond those demonstrated in this work.

An intriguing direction for further research is to explore how properties particularly characteristic of proteins may expand the computational capabilities of molecular commutation. In this work, we restricted our analysis to pairwise dimerization of the interacting species. Proteins, however, readily form higher-order complexes, as exemplified by three- and four-stranded coiled coils^39^. Incorporating a broader range of protein interaction mechanisms, including multimerization and cooperative binding, into molecular commutation networks may give rise to higher-order concentration dependencies and thereby enable computational functions that are difficult to achieve in purely dimerization-based systems. For example, in the protein classifiers presented in this work (Fig. 4B–F), such interactions could sharpen the transitions in classifier output across the intricate decision boundaries already achievable through dimerization alone. Thus, the greater complexity of protein interactions, while complicating their modeling, may provide additional degrees of freedom for both naturally evolved and artificially engineered molecular computing systems.

The present findings are also particularly interesting in the context of our recent work demonstrating that molecular commutation enables molecular signaling networks to compensate for temperature-induced variations in binding affinities or, conversely, to exhibit predefined temperature-dependent responses^3^. Although these capabilities were originally demonstrated using nucleic acid networks, the underlying mechanism is not specific to nucleic acids. Together, the two studies suggest that analogous compensatory or programmable temperature-dependent behavior may be achieved directly within protein interaction networks. This raises the intriguing possibility that nature may exploit molecular commutation not only to integrate multiple biochemical signals but also to regulate the sensitivity of protein-mediated signaling to changes in physicochemical conditions.

A major challenge in studying such networks is translating computational designs into experimental systems, particularly given the limited accuracy of existing affinity predictors. Even for nucleic acids, whose interactions are considerably better understood, predicted dissociation constants can deviate substantially from experimental values. Despite remarkable advances in protein structure prediction, accurate prediction of protein–protein binding affinities remains considerably more challenging. For coiled-coil interactions, relatively simple sequence-based, data-driven models have been shown to outperform more elaborate structure-based predictors^32^ and continue to provide the basis for advances in quantitative interaction prediction^30^. At present, structure-based tools such as AlphaFold^44^, Boltz-2^40^ and PyRosetta^45^ are therefore best used for final structural assessment of peptide sets selected using linear affinity models, rather than serving as standalone affinity predictors. Further advances in structure-based affinity prediction could, however, expand the scope of network design beyond well-characterized protein families and provide deeper insights into the principles of information processing in living cells.

It is important, however, to distinguish the limitations of current affinity prediction tools from those of the molecular commutation principle itself. Inaccuracies in predicted affinities may compromise the performance of individual network designs and necessitate additional experimental optimization of their sequences and component concentrations. They do not, however, constitute an intrinsic limitation of the computational mechanism. Given the vast size of the protein sequence space, it is reasonable to expect that alternative sets of sequences could be identified for the same computational function, although the extent of this design flexibility remains to be established experimentally.

A complementary avenue of research would be to adopt an approach that does not rely on affinity prediction, by directly investigating molecular networks for which substantial numbers of pairwise interactions have already been quantitatively characterized^36^. Such an approach would enable more reliable assessments of the computational capabilities of specific protein networks. Its scope, however, would necessarily be restricted to relatively well-characterized protein families, potentially overlooking less extensively studied networks with an equally rich or even greater computational repertoire. These two approaches – the design of networks using predicted affinities and the exploration of experimentally characterized interaction networks – may therefore complement each other in elucidating the role of molecular commutation in protein-based information processing.

Taken together, our findings highlight reversible protein–protein interactions as a versatile basis for molecular computation and suggest that molecular commutation may represent a general mechanism underlying complex decision-making in biological systems.

## Materials and methods

### Calculation of equilibrium concentrations in peptide networks

We modeled networks of reversibly interacting peptides, accounting for all homo- and heterodimers. Equilibrium concentrations were calculated using the iterative method employed in our previous work^3^, following van Dorp et al.^46^:

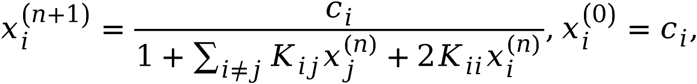

Here, c_i_ is the total concentration of peptide i, x_i_ is its free concentration at iteration n, and K_ij_ is the association constant (the reciprocal of the dissociation constant). The factor of two for homodimers accounts for the consumption of two identical monomers. Damped iterations (coefficient 0.5) or Newton refinement were used where necessary. Additionally, EQTK package^47^ was used to independently validate the equilibrium calculations.

### Definition of the peptide sequence space

We restricted the sequence space to peptides favoring dimeric coiled coils, following established sequence–structure relationships^28,39^. The 21-, 28- and 35-residue peptides comprised three, four and five complete heptads, respectively, each in the register *gabcdef*. The 24-residue peptides began with a partial heptad (*def*) followed by three complete *gabcdef* repeats.

We fixed leucine at every *d* position. Reading from the N-terminus, the allowed patterns at position *a* were INI, VNV, INV and VNI for 21- and 24-residue peptides, IINI, INII, VVNV, IVNV, VNVV, VINI, INNI and VNNV for 28-residue peptides, and IINII, INIII, IIINI, ININI, VINIV and VNINV for 35-residue peptides. Residues at positions *b* and *c* alternated between AS and SA in successive complete heptads, starting with SA for 21- and 24-residue peptides and AS for 28- and 35-residue peptides.

At positions *e* and *g* of complete heptads, we allowed K and Q for positively charged peptides, E, Q and A for negatively charged peptides, and E, K, Q and A for mixed-charge peptides. To permit spectrophotometric concentration measurements, we placed tryptophan at position *f* of the second complete heptad in 21- and 24-residue peptides and of the third in 28- and 35-residue peptides. The remaining *f* positions contained serine or a residue of opposite charge to the predominant charged residue at *e* and *g* (E in positively charged peptides and K in negatively charged peptides). In mixed-charge peptides, we replaced serine with K or E as needed to adjust the net charge. The N-terminal *def* segment of 24-residue peptides was LQE, LEK or LQS in the positive, negative or mixed-charge mode, respectively.

We estimated net charge by subtracting the number of E and D residues from the number of K and R residues. We retained peptides with an absolute net charge of 2–6 for lengths of up to 28 residues and 2–7 for 35-residue peptides.

Initial sequence pools were generated by enumerating or sampling permitted combinations. Mixed-charge pools included predefined residue pairs (e.g., KK, EE, KQ and QE) and random sequences enriched in E and K. Duplicate sequences, sequences outside the charge limits and sequences with excessive predicted homodimerization were excluded. Up to 450 accepted mixed-charge sequences per length were retained in the initial pools. Subsequent mutations were not restricted to these pools.

### Consensus prediction of coiled-coil interaction affinities

We combined four sequence-based scoring models implemented in pyccscore: iCipa-nter, iCipa-vert, bCipa and the Potapov model^30–32^. For each peptide pair, parallel and antiparallel arrangements with axial shifts from −7 to +7 residues were evaluated. The most favorable score for each model was retained, its sign was chosen so that larger values indicate stronger binding, and scores from both orders of the peptide pair were averaged to ensure symmetry.

The consensus model was calibrated against 14 measured dissociation constants: ten from Thomas et al.^33^ and four from Aronsson et al.^29^. We standardized the individual scores and used ridge regression to predict log_10_ K_d_ (K_d_ expressed in molar units). Throughout this work, affinity is expressed as pK_d_ = −log_10_ K_d_.

The means, standard deviations and regression coefficients, respectively, were: iCipa-nter (63.23155, 14.72252, −0.416036); iCipa-vert (59.64253, 13.43164, −0.377758); bCipa (48.74619, 21.41612, −0.150955); and Potapov (7.40730, 0.43130, −0.807139). The intercept was −7.260992 and the ridge regularization parameter was 2.03. Leave-one-out cross-validation included refitting the standardization and regression steps in every fold. The fitted model reproduced the calibration data with a Pearson correlation coefficient of 0.961 and a root-mean-square error of 0.452 pK_d_ units, whereas leave-one-out cross-validation gave 0.917 and 0.643 pK_d_ units, respectively; the latter value defines the affinity uncertainty used in the Monte Carlo analyses.

### Sequence optimization for prescribed interaction networks and logic gates

#### Design objective

We specified each target network as a graph in which nodes represent peptides and edges represent desired interactions. To optimize peptide sequences, we minimized the sum of two complementary losses: a graph loss quantifying deviations from the target affinities and binding geometries, and a functional loss quantifying deviations from the desired network output.

#### Graph loss

The graph loss penalized violations of five types of constraints. First, target affinities were required to lie within prescribed ranges. Second, affinity hierarchies specified minimum differences between the affinities of stronger and weaker interactions to favor binding to the intended partners. Third, upper affinity limits for non-target interactions and homodimers reduced competition from unintended complexes. Fourth, orientation and register constraints favored parallel, zero-shift coiled coils where required. Finally, we encouraged agreement among the four individual prediction models on the prescribed affinity hierarchies, rather than relying solely on the consensus predictor.

For a constraint violation of magnitude z > 0, we used the penalty H(z) = az^2^ + bz, with H(z) = 0 for z ≤ 0. The quadratic and linear weights (a, b) were (30, 6) for target affinity bounds, (25, 5) for affinity hierarchies and non-target affinity limits, and (0.5, 1.5) for the optional slippage criterion. Incorrect orientation and register incurred penalties of 60 and 45, respectively. For each affinity hierarchy, we counted the number of individual predictors that ranked the two interactions in the prescribed order. Agreement among at least three predictors incurred no additional penalty; agreement among only two, one or none incurred penalties of 8, 16 or 24, respectively.

We also rewarded designs in which target affinity differences exceeded the required minima or unintended interactions were weaker than required. For each hierarchy, we subtracted 0.4 from the graph loss per pK_d_ unit by which the predicted difference exceeded the required minimum. For each non-target interaction, including homodimers, we subtracted 0.15 from the graph loss per pK_d_ unit by which its predicted affinity fell below the upper limit. We capped each margin at 1.5 pK_d_ units. The JSON configuration files specify the constraints for each gate.

#### Functional loss for Boolean gates (Figs. 2 and 3)

For each input combination, we calculated the normalized output as the equilibrium concentration of free S divided by its total concentration. For nonconstant gates, we defined u as the smallest normalized output among True states and v as the largest among False states. We used two measures of output separation: the absolute gap, Δ = u − v, and the fold change, F = u/max(v, 0.005). A minimum fold change ensures relative contrast between True and False signals, whereas a minimum absolute gap excludes cases in which both signals are close to zero despite a large fold change.

The functional loss included a term −12Δ, which favored increasing the output gap even when all prescribed thresholds were satisfied. To this term we added a penalty H for each violation of a gate-specific threshold. The weights (a, b) were (90, 18) when Δ fell below its threshold; (50, 8) when the weakest True output u fell below its threshold or the strongest False output v exceeded its threshold; and (4, 1) when F fell below its threshold.

#### Sequence search and concentration optimization

We minimized the total loss over peptide sequences using multistart simulated annealing. For gates with fixed input and output sequences, only the auxiliary peptide sequences were optimized. At the start of each run, one sequence was selected from its initial pool for each variable node. At each iteration, we randomly selected a variable peptide and either replaced its sequence with another from its pool (30% probability) or introduced a local mutation (70%). Mutations altered the hydrophobic core pattern, the residues at positions e and g within a heptad, or individual residues at either position. Peptide length could also change when multiple lengths were permitted. We checked the charge constraints and rejected duplicate sequences.

Moves that decreased the loss were accepted, whereas moves that increased the loss were accepted with the Boltzmann probability of simulated annealing. The annealing temperature decreased geometrically from 8 to 0.15. The designs reported here were obtained with a budget of 32 restarts and 2,500 iterations per restart.

For the best distinct sequence candidates, we optimized the total peptide concentrations using the Nelder–Mead algorithm and retained the resulting gates for robustness assessment.

#### Robustness screening of gate candidates

For each candidate, we calculated the affinity matrix from its peptide sequences and used Monte Carlo simulations to assess how well the gate preserved its function under perturbations to affinities and total concentrations.

In each Monte Carlo realization, we independently perturbed the pK_d_ of each interaction with zero-mean Gaussian noise with a standard deviation of 0.643 (the leave-one-out RMSE of the consensus predictor). We preserved the symmetry of the affinity matrix and used the same perturbed matrix for all input states within a realization. Dissociation constants above 10^−2^ M were capped at that value. To model dispensing errors, we independently multiplied each peptide’s total concentration in each input state by a normally distributed factor with a mean of 1, a standard deviation of 0.015 and a lower bound of 0.1.

For each nonconstant gate, we ranked candidates by the fraction of Monte Carlo realizations in which both Δ and F met their respective criteria and retained the top-performing candidate.

#### Concentration refinement and final robustness assessment

For this top-performing candidate, we then used Adam^48^ to optimize a single set of peptide concentrations jointly across the nominal affinity matrix and an ensemble of perturbed matrices (with a typical ensemble size of 96-256). We held the peptide sequences and the total concentration of S fixed. We varied the total concentrations of the auxiliary peptides and the ON-state concentrations of the inputs between 0.1 and 20 μM, keeping absent inputs at zero.

Using the refined concentrations, we evaluated the selected gate in 400 Monte Carlo realizations. In each realization of a nonconstant gate, we defined the output threshold as the geometric mean of the lowest and highest normalized outputs across all input combinations, *T*_geom_ = √(*y*_min_ · *y*_max_). The gate passed if every True-state output exceeded *T*_geom_ and every False-state output fell below it. For the constant gates, all four normalized outputs had to be at most 0.20 for CONST_0 or at least 0.80 for CONST_1. We defined the pass rate as the fraction of realizations satisfying the corresponding criterion.

Finally, we used Adam to optimize the peptide concentrations separately for each perturbed affinity matrix and reevaluated the gate against the same pass criterion. This complementary analysis assessed whether concentration reoptimization could recover gate function after affinity perturbations.

### Design of peptide networks with predefined decision boundaries

We used a two-stage inverse-design strategy based on our gradient-based framework^25^. First, we optimized the dissociation constants and component concentrations of compact interaction networks without specifying peptide sequences. Second, we searched for sequences that reproduced the target affinities and decision boundaries, then refined the concentrations at fixed sequence-predicted affinities.

#### Target boundaries and classification loss

In the initial (unscaled) system, the total concentrations of the two inputs I_1_ and I_2_ ranged from 0 to *C* = 200 nM. We denote the input concentrations normalized by *C* as *u* and *v*, respectively. The network predicts class 1 when the equilibrium free concentration of the output peptide S exceeds the threshold τ = 50 nM, and class 0 otherwise. Table 1 defines the class-1 regions for the five target geometries (Fig. 4B–F). Its last two columns give the input ranges and output thresholds used after rescaling for sequence design, as described under Sequence design and concentration reoptimization.

**Table 1.** Target decision geometries and concentration scales. Class-1 conditions are expressed in normalized input coordinates; all other points belong to class 0. The last two columns refer to the rescaled systems used for sequence design and concentration reoptimization.

| **Geometry** | **Condition for class 1** | **Input range (nM)** | **Output threshold τ (nM)** |
|---|---|---|---|
| Parabola | *v* > 4*u*(1 − *u*) | 0–2,000 | 500 |
| Bandpass | 1.25*u* + 0.05 < *v* < 1.25*u* + 0.30 | 0–3,000 | 750 |
| Circular arc | *u*<sup>2</sup> + (*v* − 1)<sup>2</sup> > 1 | 0–1,000 | 250 |
| Angle | 0.5*u* < *v* < 2*u* | 0–3,000 | 750 |
| Closed circle | (*u* − 0.5)<sup>2</sup> + (*v* − 0.5)<sup>2</sup> > 0.15<sup>2</sup> | 0–3,000 | 750 |

Let *s*_k_ be the equilibrium free concentration of S for the *k-*th input combination. We define the logit as

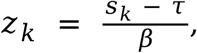

where β = 5 nM in the unscaled system unless otherwise specified. For a labeled set *A*, with binary target labels *y*_k_ (0 or 1), we define the binary cross-entropy (BCE) as

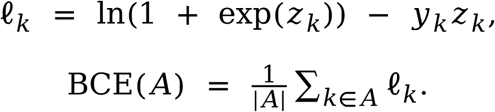

We also define the mean squared logit over a set Γ of points sampled along the target contour:

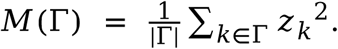

Minimizing BCE favors correct classification with a margin from the output threshold, whereas minimizing *M*(Γ) brings the free output concentration to the threshold along the target contour.

#### Optimization of interaction networks

We first screened candidate interaction topologies without specifying peptide sequences. The topologies differed in the number of components and in the set of permitted interactions. For each topology, we fixed the association constants of excluded interactions at zero and optimized the dissociation constants of the permitted interactions and total non-input concentrations in logarithmic coordinates. The bounds in the unscaled system were 1–1,000 nM for dissociation constants and 1– 400 nM for total concentrations.

For topology screening, we minimized a weighted BCE on a 31 × 31 grid using Adam. We denote an *n* × *n* grid spanning the input domain by *G*_n_. To emphasize correct classification near the target boundary, we assigned each input combination a weight that decreased with its distance *d*_k_ to the boundary:

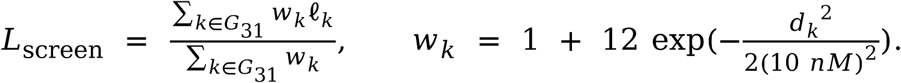

Here, β was set to 3 nM during screening and adjusted to the local magnitude of the output gradient during subsequent refinement. We also used nonlinear least-squares fitting on points sampled along the target contour. This minimized the estimated displacement of the output contour from the target (the deviation from τ divided by a lower-bounded normal slope) while penalizing slopes below a prescribed minimum. Additional refinement increased the output separation of the two classes while constraining the displacement of the boundary. We ranked the resulting networks by contour error and classification accuracy on a 121 × 121 grid and selected compact, high-performing topologies for sequence design.

For the sequence-design stage, we used previously obtained affinity matrices and concentrations for the parabolic, bandpass, angular and closed-circle designs. For the circular-arc design, we refitted the selected topology using contour-based least squares, with a lower dissociation-constant bound of 2 nM.

#### Sequence design and concentration reoptimization

Before sequence design, we multiplied the dissociation constants, total peptide concentrations, *C*, τ and β by a common factor. This brought the target affinities within the accessible peptide range without changing the boundary in normalized coordinates. The factors were 5, 10 and 15, yielding the input ranges and thresholds listed in the last two columns of Table 1.

We optimized four-heptad mixed-charge peptides by simulated annealing, as for the Boolean gates, minimizing the sum of the graph and functional losses. The graph loss penalized deviations from the target affinities (with an asymmetric tolerance of −0.22 to +0.28 pK_d_ units and additional quadratic penalties for deviations from the exact targets), violations of affinity hierarchies, and nonparallel or shifted alignments. It also imposed soft upper affinity limits of 4.5 pK_d_ units for non-target interactions (4.1 for the bandpass design) and 4.35 for homodimers.

During sequence search, the functional component of the loss was

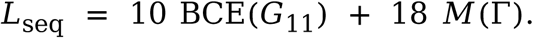

For each design, we performed 48 restarts of 2,500 iterations and retained up to 24 distinct candidates for concentration refinement.

After sequence selection, we refined the non-input concentrations using L-BFGS-B^49^ at fixed sequence-predicted affinities. The concentration loss was

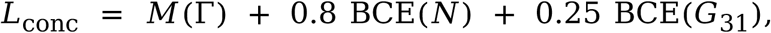

where *N* consists of points sampled 4 nM (before rescaling) to either side of the target contour along its normal. For each candidate, three fits were initialized at 0.5×, 1× and 2× the rescaled non-input concentrations from the first stage; the fit with the lowest loss was retained. Concentration bounds were 1–400 nM before rescaling.

We evaluated the refined candidates on a 121 × 121 grid and ranked them by contour error, then classification accuracy and BCE. The contour error was defined as the average of the two directional mean nearest-neighbor distances between the sampled predicted and target boundaries. The selected sequences, predicted affinity matrices and fitted concentrations are listed in the Supplementary Methods.

### Classification of the Banana dataset

We used the first predefined split of the Banana benchmark dataset^42,43^, which contains 400 training samples and 4,900 test samples. Stratified sampling divided the 400 samples into 320 for training and 80 for validation. We mapped the two features linearly to total concentrations of I_1_ and I_2_, using the minimum and maximum of each feature in the 320 training samples to define 0 and 200 nM. We clipped values outside this range to the nearest endpoint. The 4,900 test samples were reserved for evaluation.

#### From training samples to two target boundaries

First, we aimed to identify the target decision boundaries independently of the protein network training process. To this end, we identified two nested elliptical arcs that effectively separate the two classes.

The region between these arcs represented class +1, and the regions inside the smaller arc and outside the larger arc represented class −1 (Fig. 5B). We assigned labels to a uniform 41 × 41 grid according to this geometry, rather than the original sample labels.

We then followed the two-stage strategy described above, with a different output rule. Instead of comparing a single peptide’s free concentration with a fixed threshold, we compared the equilibrium free concentrations *s*_1,k_ and *s*_2,k_ of two output peptides, S_1_ and S_2_. Class +1 was predicted when *s*_1,k_ exceeded *s*_2,k_; otherwise class −1 was predicted. The corresponding class labels were encoded as 1 and 0, respectively, for BCE.

For each candidate topology, we used L-BFGS-B to optimize the permitted dissociation constants and non-input concentrations on the 41 × 41 grid, with the same parameter bounds as above. We minimized BCE using the logit

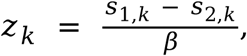

where β was determined for each candidate by minimizing BCE at its initial parameters and then held fixed during fitting. Among candidates whose accuracy on an independent 80 × 80 grid was within two percentage points of the maximum, we selected the network with the highest accuracy on the 80 original validation samples. The selected topology comprised eight peptides and nine permitted interactions; its β was 0.0014412 nM in the unscaled system.

#### Sequence design and concentration refinement

Sequence design and concentration refinement followed the same procedure as for the fixed-threshold classifiers, with the following modifications. We allowed both four- and five-heptad peptides and scaled the target dissociation constants and concentrations by a factor of eight before sequence design. The graph-loss tolerance was ±0.12 pK_d_ units, and the soft upper limits for non-target interactions and homodimerization were 4.1 and 4.0 pK_d_ units, respectively.

For the functional loss during simulated annealing, we used a set *A* comprising a uniform 15 × 15 grid and points 5 nM (before rescaling) to either side of each target arc along its normal, with labels assigned according to the same geometry. To account for variation in the total free output concentration, we normalized the output difference. The logit and functional loss were

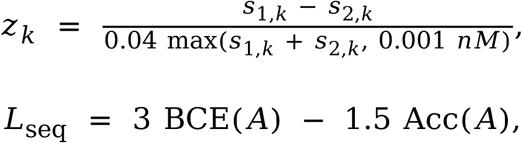

where all concentrations in the logit are expressed in the unscaled system and Acc(*A*) is the fraction of correctly classified points. We performed 40 restarts of 2,500 iterations and retained up to 24 distinct candidates for concentration refinement.

We refitted the non-input concentrations at fixed sequence-predicted affinities using L-BFGS-B^49^ with gradients obtained by implicit differentiation of the equilibrium mass balances. We used multiple starting points: the previously obtained concentrations, including a solution aligned to the target output-switching levels, and randomly generated or randomly perturbed concentration vectors. In contrast to sequence search, the concentration fits used the unnormalized output-difference logit defined above. We first minimized BCE on a 21 × 21 subset of the training grid at progressively smaller β values and then refined the best solutions on the full 41 × 41 grid at β = 0.0014412 nM (unscaled). We ranked solutions by accuracy on the separate 80 × 80 grid.

The selected network comprised five four-heptad and three five-heptad peptides. After rescaling, the input concentrations ranged from 0 to 1,600 nM (Fig. 5B). To assess how closely the network reproduced the target geometry, we compared its predictions with the arc-based labels on an independent 160 × 160 grid.

#### Evaluation on the original dataset

For evaluation on the original 4,900-sample test partition, we applied the same feature scaling followed by the eightfold concentration scaling used for sequence design. The class prediction followed the same winner-take-all rule, and accuracy was defined as the fraction of samples whose predicted class matched the original label. This evaluation is distinct from the evaluation against geometrically generated labels.

## Author contributions

E.S.K. designed the study; A.A.P. wrote the code and carried out optimizations; E.S.K. and A.A.P. visualized and validated data; E.S.K. wrote the original draft; M.P.N. edited the manuscript and supervised the project.

## Competing interests

M.P.N. is the inventor and the applicant of the related patent RU2756476C2.

## Declaration of generative AI and AI-assisted technologies in the writing process

During the preparation of this work, the authors used generative AI in order to translate parts of the original draft from Russian into English. After using this tool, the authors reviewed and edited the content as needed and take full responsibility for the content of the published article.

## References

1. Nikitin, M. P. Non-complementary strand commutation as a fundamental alternative for information processing by DNA and gene regulation. Nature Chemistry 15, 70–82 (2023).

2. Nikitin, M. P. Molecular computing device based on essentially non-complementary single-stranded nucleic acids with low mutual affinity. Patent RU2756476C2, 2021 (filed 2019).

3. Korenkov, E. S. & Nikitin, M. P. Enabling molecular signaling with temperature and ionic-strength independence or programmable dependence. Nat Commun 17, 8895 (2026).

4. Antebi, Y. E. et al. Combinatorial Signal Perception in the BMP Pathway. Cell 170, 1184–1196.e24 (2017).

5. Klumpe, H. E., Garcia-Ojalvo, J., Elowitz, M. B. & Antebi, Y. E. The computational capabilities of many-to-many protein interaction networks. Cell Systems 14, 430–446 (2023).

6. Su, C. J. et al. Ligand-receptor promiscuity enables cellular addressing. Cell Systems 13, 408–425.e12 (2022).

7. Aykul, S. & Martinez-Hackert, E. Transforming Growth Factor-β Family Ligands Can Function as Antagonists by Competing for Type II Receptor Binding. Journal of Biological Chemistry 291, 10792–10804 (2016).

8. Buchler, N. E. & Cross, F. R. Protein sequestration generates a flexible ultrasensitive response in a genetic network. Molecular Systems Biology 5, 272 (2009).

9. Maslov, S. & Ispolatov, I. Propagation of large concentration changes in reversible protein-binding networks. Proc. Natl. Acad. Sci. U.S.A. 104, 13655–13660 (2007).

10. Heo, M., Maslov, S. & Shakhnovich, E. Topology of protein interaction network shapes protein abundances and strengths of their functional and nonspecific interactions. Proceedings of the National Academy of Sciences 108, 4258–4263 (2011).

11. Chen, Z. et al. A synthetic protein-level neural network in mammalian cells. Science 386, 1243–1250 (2024).

12. Lu, M. S., Mauser, J. F. & Prehoda, K. E. Ultrasensitive Synthetic Protein Regulatory Networks Using Mixed Decoys. ACS Synthetic Biology 1, 65–72 (2011).

13. Dueber, J. E., Yeh, B. J., Chak, K. & Lim, W. A. Reprogramming Control of an Allosteric Signaling Switch Through Modular Recombination. Science 301, 1904–1908 (2003).

14. Miyamoto, T. et al. Rapid and orthogonal logic gating with a gibberellin-induced dimerization system. Nature Chemical Biology 8, 465–470 (2012).

15. Razavi, S., Su, S. & Inoue, T. Cellular Signaling Circuits Interfaced with Synthetic, Post-Translational, Negating Boolean Logic Devices. ACS Synthetic Biology 3, 676–685 (2014).

16. Lajoie, M. J. et al. Designed protein logic to target cells with precise combinations of surface antigens. Science 369, 1637–1643 (2020).

17. Oostindie, S. C. et al. Logic-gated antibody pairs that selectively act on cells co-expressing two antigens. Nature Biotechnology 40, 1509–1519 (2022).

18. Nikitin, M. P., Shipunova, V. O., Deyev, S. M. & Nikitin, P. I. Biocomputing based on particle disassembly. Nature Nanotechnology 9, 716–722 (2014).

19. Cherkasov, V. R., Mochalova, E. N., Babenyshev, A. V. & Nikitin, M. P. All-in-one biocomputing nanoagents with multilayered transformable architecture based on DNA interfaces. Theranostics 15, 8451–8472 (2025).

20. Okumura, S. et al. Nonlinear decision-making with enzymatic neural networks. Nature 610, 496–501 (2022).

21. Liu, J. et al. Interpretable molecular decision-making with DNA-based scalable and memory-efficient tree computation. Nat Commun 16, 10311 (2025).

22. Chernov, N. O., Korenkov, E. S. & Nikitin, M. P. Biocomputing and neural network-like capabilities of miRNA networks. Preprint at 10.64898/2026.12.08.772181 (2026).

23. Sun, C., Liu, X., Zhong, J., Zhou, Q. & Cheng, J. Reusable noncomplementary DNA-based neural network. Journal of the American Chemical Society 147, 34339–34349 (2025).

24. Tkachenko, A. V., Mognetti, B. M. & Maslov, S. Evolutionary chemical learning in dimerization networks. *Phys*. Rev. E 114, 035404 (2026).

25. Zagitov, A. A. et al. Backpropagation in molecular neural networks: teaching DNA to solve machine learning tasks. Preprint at 10.20944/preprints202601.0088.v1 (2026).

26. Parres-Gold, J., Levine, M., Emert, B., Stuart, A. & Elowitz, M. B. Contextual computation by competitive protein dimerization networks. Cell 188, 1984–2002.e17 (2025).

27. Apostolovic, B., Danial, M. & Klok, H.-A. Coiled coils: attractive protein folding motifs for the fabrication of self-assembled, responsive and bioactive materials. Chem Soc Rev 39, 3541–75 (2010).

28. Lupas, A. N. & Bassler, J. Coiled Coils -A Model System for the 21st Century. Trends Biochem Sci 42, 130–140 (2017).

29. Aronsson, C. et al. Self-sorting heterodimeric coiled coil peptides with defined and tuneable self-assembly properties. Sci Rep 5, 14063 (2015).

30. Boldridge, W. C. et al. A multiplexed bacterial two-hybrid for rapid characterization of protein-protein interactions and iterative protein design. Nat Commun 14, 4636 (2023).

31. Mason, J. M., Schmitz, M. A., Müller, K. M. & Arndt, K. M. Semirational design of Jun-Fos coiled coils with increased affinity: Universal implications for leucine zipper prediction and design. Proc Natl Acad Sci U S A 103, 8989–94 (2006).

32. Potapov, V., Kaplan, J. B. & Keating, A. E. Data-driven prediction and design of bZIP coiled-coil interactions. PLoS Comput Biol 11, e1004046 (2015).

33. Thomas, F., Boyle, A. L., Burton, A. J. & Woolfson, D. N. A set of de novo designed parallel heterodimeric coiled coils with quantified dissociation constants in the micromolar to sub-nanomolar regime. J Am Chem Soc 135, 5161–6 (2013).

34. Fink, T. et al. Design of fast proteolysis-based signaling and logic circuits in mammalian cells. Nature Chemical Biology 15, 115–122 (2018).

35. Plaper, T. et al. Designed allosteric protein logic. Cell Discovery 10, 8 (2024).

36. Orozco-Estrada, A., Flores-Nuño, D., Mendizabal-Ruiz, G., Borrayo, E. & Morales, J. A. Programmable Biochemical Logic Computation Through Repurposing Natural bZIP Protein Interaction Networks. Preprint at 10.64898/2026.07.29.741539 (2026).

37. Reinke, A. W., Baek, J., Ashenberg, O. & Keating, A. E. Networks of bZIP Protein-Protein Interactions Diversified Over a Billion Years of Evolution. Science 340, 730–734 (2013).

38. Crooks, R. O., Lathbridge, A., Panek, A. S. & Mason, J. M. Computational Prediction and Design for Creating Iteratively Larger Heterospecific Coiled Coil Sets. Biochemistry 56, 1573–1584 (2017).

39. Harbury, P. B., Zhang, T., Kim, P. S. & Alber, T. A Switch Between Two-, Three-, and Four-stranded Coiled Coils in GCN4 Leucine Zipper Mutants. Science 262, 1401–1407 (1993).

40. Passaro, S. et al. Boltz-2: Towards Accurate and Efficient Binding Affinity Prediction. Preprint at 10.1101/2025.06.14.659707 (2025).

41. Pettersen, E. F. et al. UCSF ChimeraX: Structure visualization for researchers, educators, and developers. Protein Science 30, 70–82 (2021).

42. Diethe, T. gunnar_raetsch_benchmark_datasets: Original version. Zenodo 10.5281/zenodo.18110 (2015).

43. Rätsch, G., Onoda, T. & Müller, K.-R. Soft Margins for AdaBoost. Mach. Learn. 42, 287– 320 (2001).

44. Jumper, J. et al. Highly accurate protein structure prediction with AlphaFold. Nature 596, 583–589 (2021).

45. Chaudhury, S., Lyskov, S. & Gray, J. J. PyRosetta: a script-based interface for implementing molecular modeling algorithms using Rosetta. Bioinformatics 26, 689–91 (2010).

46. van Dorp, M. G. A., Berger, F. & Carlon, E. Computing equilibrium concentrations for large heterodimerization networks. Physical Review E 84, 036114 (2011).

47. Dirks, R. M., Bois, J. S., Schaeffer, J. M., Winfree, E. & Pierce, N. A. Thermodynamic Analysis of Interacting Nucleic Acid Strands. SIAM Review 49, 65–88 (2007).

48. Kingma, D. P. & Ba, J. L. Adam: A Method for Stochastic Optimization. in 3rd International Conference on Learning Representations (ICLR 2015) (San Diego, CA, 2015).

49. Morales, J. L. & Nocedal, J. Remark on “algorithm 778: L-BFGS-B: Fortran subroutines for large-scale bound constrained optimization”. ACM Trans. Math. Softw. 38, 1–4 (2011).

