## Supplementary Information for "Encoding collective computational functions in protein sequences"

E-mail: nikitin.mp@sirius.ru, max.nikitin@gmail.com

### Supplementary Figures

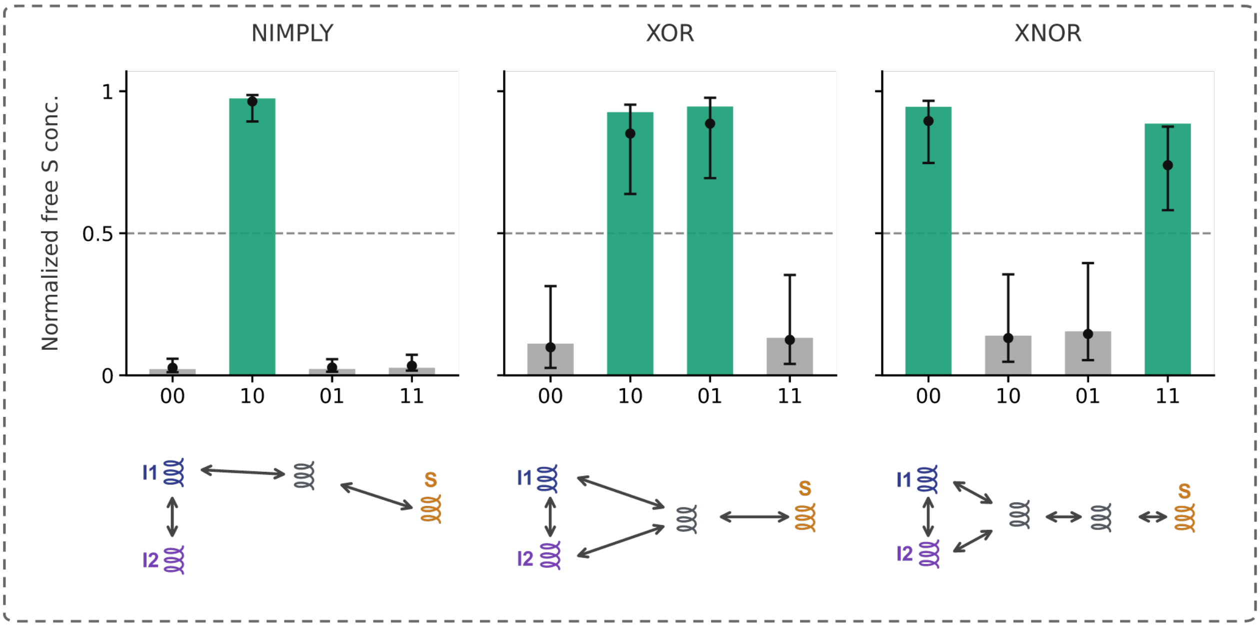


**Supplementary Fig. 1 | Alternative compact two-input logic gates.** Normalized free $S$ concentrations ([S] / $S_{\text{total}}$, equilibrium free divided by total $S$) and interaction topologies for NIMPLY (4 peptides), XOR (4 peptides), and XNOR (5 peptides) allowing direct I1–I2 binding without shared I1, I2, and S sequences. Binary input states are specified as (I1, I2). Edges represent interactions stronger than a predefined threshold, whereas all pairwise interactions are included in the simulations.The gate outputs are shown as the equilibrium concentration of free S normalized to the total S concentration. Bars show the outputs of the optimized networks. Black markers indicate median outputs of the optimized networks subjected to perturbations in component concentrations and interaction affinities (400 Monte Carlo simulations per gate), accounting for uncertainties in component concentrations and predicted affinities. Error bars span the 10th–90th percentile range.

### Supplementary Tables

**Supplementary Table 1 | Summary of the 16 two-input Boolean logic gates with shared I1, I2, and S (Fig. 3B–D, Supplementary Fig. 1) and the reference YES gate (Fig. 2B).** Outputs are normalized free *S* concentrations ($[S] / S_{\text{total}}$) at consensus-predicted affinities. Monte Carlo pass rates represent the fraction of n = 400 realizations of the perturbed optimized matrix that yield a functional logic gate according to the geometric-mean threshold criterion (see Methods). For constant gates, all normalized outputs are required to be ≤0.20 for CONST_0 or ≥0.80 for CONST_1. In static mode, the same nominal concentrations were used for all realizations, subject to simulated dispensing errors; in refit mode, they were reoptimized separately for each perturbed affinity matrix.

| Logic gate | Figure | Minimal True-state output across all input combinations | Maximal False-state output across all input combinations | Static MC pass rate | Refit MC pass rate |
| --- | --- | --- | --- | --- | --- |
| YES | Fig. 2B | 0.995 | 0.036 | 100.0% | 100.0% |
| CONST_1 | Fig. 3B | 1.000 | — | 100.0%* | 100.0%* |
| CONST_0 | Fig. 3B | — | 0.021 | 94.2%* | 94.2%* |
| YES_I1 | Fig. 3B | 0.947 | 0.023 | 100.0% | 100.0% |
| NOT_I1 | Fig. 3B | 0.616 | 0.059 | 100.0% | 100.0% |
| YES_I2 | Fig. 3B | 0.886 | 0.039 | 100.0% | 100.0% |
| NOT_I2 | Fig. 3B | 0.760 | 0.041 | 100.0% | 100.0% |
| OR | Fig. 3C | 0.894 | 0.051 | 98.2% | 100.0% |
| NOR | Fig. 3C | 0.553 | 0.031 | 96.8% | 100.0% |
| AND | Fig. 3C | 0.833 | 0.043 | 57.0% | 99.8% |
| NAND | Fig. 3C | 0.655 | 0.072 | 90.5% | 99.8% |
| XOR | Fig. 3C | 0.690 | 0.143 | 38.0% | 99.8% |
| XNOR | Fig. 3C | 0.663 | 0.141 | 39.8% | 98.5% |
| IMPLY_I1 | Fig. 3D | 0.769 | 0.054 | 94.2% | 99.8% |
| NIMPLY_I1 | Fig. 3D | 0.771 | 0.055 | 51.2% | 99.8% |
| IMPLY_I2 | Fig. 3D | 0.784 | 0.045 | 97.2% | 100.0% |
| NIMPLY_I2 | Fig. 3D | 0.626 | 0.101 | 39.2% | 98.8% |
| NIMPLY | Supplementary Fig. 1 | 0.968 | 0.043 | 96.8% | 100.0% |
| XOR | Supplementary Fig. 1 | 0.900 | 0.152 | 95.2% | 100.0% |
| XNOR | Supplementary Fig. 1 | 0.821 | 0.200 | 87.2% | 99.8% |

### Supplementary Methods

Here, we provide peptide sequences, total peptide concentrations, and pairwise binding affinities for all networks shown in Figs. 2B, 3, 4, and 5. Binding affinities are expressed as $\mathrm{p}K_\mathrm{d} = -\log_{10} K_\mathrm{d}$, with $K_\mathrm{d}$ in M; and were predicted using the four-model consensus predictor (see Methods).

#### *YES gate (Fig. 2B)*

Sequences and total concentrations:

| ID | Role | Sequence (N–C) | Length, aa | Total conc. (False / True), µM |
| --- | --- | --- | --- | --- |
| **I** | Input | EIASLEKEISALEKENASLEWEISALEK | 28 | 0 / 12.50 |
| **Q** | | KIASLKEQISALKEQNASLKWKISALKE | 28 | 5.00 |
| **S** | Output | EIASLAKEVSALQSENASLEWEVSALAK | 28 | 0.50 |

Consensus-predicted pairwise binding affinities (four-model consensus predictor, $\mathrm{p}K_\mathrm{d}$):

| pKd | I | Q | S |
| --- | --- | --- | --- |
| **I** | 1.60 | 9.02 | 1.70 |
| **Q** | 9.02 | 3.30 | 6.78 |
| **S** | 1.70 | 6.78 | 2.64 |

#### *CONST_1 (Fig. 3B)*

Sequences and total concentrations:

| ID | Role | Sequence (N–C) | Length, aa | Total conc. (False / True), µM |
| --- | --- | --- | --- | --- |
| **S** | Output | LQSQISALKSQNASLEWKISALKS | 24 | 0.40 |

Consensus-predicted pairwise binding affinities (four-model consensus predictor, $\mathrm{p}K_\mathrm{d}$):

| pKd | S |
| --- | --- |
| **S** | 2.53 |

#### *CONST_0 (Fig. 3B)*

Sequences and total concentrations:

| ID | Role | Sequence (N–C) | Length, aa | Total conc. (False / True), µM |
| --- | --- | --- | --- | --- |
| **Q1** | | QIASLESEISALESENASLKWEISALES | 28 | 20.00 |
| **S** | Output | LQSQISALKSQNASLEWKISALKS | 24 | 0.40 |

Consensus-predicted pairwise binding affinities (four-model consensus predictor, $\mathrm{p}K_\mathrm{d}$):

| pKd | Q1 | S |
| --- | --- | --- |
| **Q1** | 3.86 | 6.46 |
| **S** | 6.46 | 2.53 |

##### *YES_I1 (Fig. 3B)*

Sequences and total concentrations:

| ID | Role | Sequence (N–C) | Length, aa | Total conc. (False / True), μM |
|---|---|---|---|---|
| **I1** | Input | KIASLKEQISALESENASLEWKISALES | 28 | 0 / 20 |
| **Q4** | | EVASLEEKISALQSKNASLKWEISALES | 28 | 13.54 |
| **S** | Output | LQSQISALKSQNASLEWKISALKS | 24 | 0.40 |

Consensus-predicted pairwise binding affinities (four-model consensus predictor, $pK_d$):

| pKd | I1 | Q4 | S |
|---|---|---|---|
| **I1** | 2.79 | 8.16 | 3.09 |
| **Q4** | 8.16 | 1.80 | 6.52 |
| **S** | 3.09 | 6.52 | 2.53 |

##### *NOT_I1 (Fig. 3B)*

Sequences and total concentrations:

| ID | Role | Sequence (N–C) | Length, aa | Total conc. (False / True), μM |
|---|---|---|---|---|
| **I1** | Input | KIASLKEQISALESENASLEWKISALES | 28 | 0 / 17.78 |
| **M1** | | EIASLESKISALKSQNASLKWKISALQS | 28 | 17.23 |
| **Q1** | | QIASLESEISALESENASLKWEISALES | 28 | 10.27 |
| **S** | Output | LQSQISALKSQNASLEWKISALKS | 24 | 0.40 |

Consensus-predicted pairwise binding affinities (four-model consensus predictor, $pK_d$):

| pKd | I1 | M1 | Q1 | S |
|---|---|---|---|---|
| **I1** | 2.79 | 8.10 | 5.19 | 3.09 |
| **M1** | 8.10 | 3.33 | 6.81 | 3.21 |
| **Q1** | 5.19 | 6.81 | 3.86 | 6.46 |
| **S** | 3.09 | 3.21 | 6.46 | 2.53 |

##### *YES_I2 (Fig. 3B)*

Sequences and total concentrations:

| ID | Role | Sequence (N–C) | Length, aa | Total conc. (False / True), µM |
| --- | --- | --- | --- | --- |
| **I2** | Input | EVASLQEAISALKSENASLEWEISALQSKVASLKS | 35 | 0 / 20 |
| **Q3** | | QVASLKKEISALQSKNASLKWEISALAS | 28 | 12.70 |
| **S** | Output | LQSQISALKSQNASLEWKISALKS | 24 | 0.40 |

Consensus-predicted pairwise binding affinities (four-model consensus predictor, p$K_d$):

| pKd | I2 | Q3 | S |
| --- | --- | --- | --- |
| **I2** | 3.40 | 7.74 | 3.81 |
| **Q3** | 7.74 | 4.17 | 6.41 |
| **S** | 3.81 | 6.41 | 2.53 |

##### *NOT_I2 (Fig. 3B)*

Sequences and total concentrations:

| ID | Role | Sequence (N–C) | Length, aa | Total conc. (False / True), µM |
| --- | --- | --- | --- | --- |
| **I2** | Input | EVASLQEAISALKSENASLEWEISALQSKVASLKS | 35 | 0 / 20 |
| **M2** | | KVASLKSKISALQSKNASLAWKISALKSEVASLQS | 35 | 19.47 |
| **Q1** | | QIASLESEISALESENASLKWEISALES | 28 | 11.84 |
| **S** | Output | LQSQISALKSQNASLEWKISALKS | 24 | 0.40 |

Consensus-predicted pairwise binding affinities (four-model consensus predictor, p$K_d$):

| pKd | I2 | M2 | Q1 | S |
| --- | --- | --- | --- | --- |
| **I2** | 3.40 | 8.88 | 4.52 | 3.81 |
| **M2** | 8.88 | 4.50 | 7.28 | 3.24 |
| **Q1** | 4.52 | 7.28 | 3.86 | 6.46 |
| **S** | 3.81 | 3.24 | 6.46 | 2.53 |

##### *OR gate (Fig. 3C)*

Sequences and total concentrations:

| ID | Role | Sequence (N–C) | Length, aa | Total conc. (False / True), µM |
|---|---|---|---|---|
| **I1** | Input | KIASLKEQISALESENASLEWKISALES | 28 | 0 / 20 |
| **I2** | Input | EVASLQEAISALKSENASLEWEISALQSKVASLKS | 35 | 0 / 13.91 |
| **Q2** | | EIASLEKEISALAKKNASLKWQISALKS | 28 | 11.94 |
| **S** | Output | LQSQISALKSQNASLEWKISALKS | 24 | 0.40 |

Consensus-predicted pairwise binding affinities (four-model consensus predictor, $pK_d$):

| pKd | I1 | I2 | Q2 | S |
|---|---|---|---|---|
| **I1** | 2.79 | 3.75 | 7.38 | 3.09 |
| **I2** | 3.75 | 3.40 | 7.96 | 3.81 |
| **Q2** | 7.38 | 7.96 | 2.91 | 6.22 |
| **S** | 3.09 | 3.81 | 6.22 | 2.53 |

##### *NOR gate (Fig. 3C)*

Sequences and total concentrations:

| ID | Role | Sequence (N–C) | Length, aa | Total conc. (False / True), µM |
|---|---|---|---|---|
| **I1** | Input | KIASLKEQISALESENASLEWKISALES | 28 | 0 / 11.50 |
| **I2** | Input | EVASLQEAISALKSENASLEWEISALQSKVASLKS | 35 | 0 / 20 |
| **M5** | | EIASLESKISALKSKNASLKWKISALKSQIASLKS | 35 | 11.05 |
| **Q1** | | KVASLQSEVSALQSKNASLEWEVSALES | 28 | 8.91 |
| **S** | Output | LQSQISALKSQNASLEWKISALKS | 24 | 0.40 |

Consensus-predicted pairwise binding affinities (four-model consensus predictor, $pK_d$):

| pKd | I1 | I2 | M5 | Q1 | S |
|---|---|---|---|---|---|
| **I1** | 2.79 | 3.75 | 9.54 | 3.86 | 3.09 |
| **I2** | 3.75 | 3.40 | 8.38 | 3.94 | 3.81 |
| **M5** | 9.54 | 8.38 | 5.33 | 7.58 | 4.70 |
| **Q1** | 3.86 | 3.94 | 7.58 | 3.75 | 6.69 |
| **S** | 3.09 | 3.81 | 4.70 | 6.69 | 2.53 |

##### *AND gate (Fig. 3C)*

Sequences and total concentrations:

| ID | Role | Sequence (N–C) | Length, aa | Total conc. (False / True), µM |
|---|---|---|---|---|
| **I1** | Input | KIASLKEQISALESENASLEWKISALES | 28 | 0 / 20 |
| **I2** | Input | EVASLQEAISALKSENASLEWEISALQSKVASLKS | 35 | 0 / 17.74 |
| **Q3** | | QVASLKKEISALQSKNASLKWEISALAS | 28 | 12.45 |
| **Q4** | | EVASLEEKISALQSKNASLKWEISALES | 28 | 13.18 |
| **S** | Output | LQSQISALKSQNASLEWKISALKS | 24 | 0.40 |

Consensus-predicted pairwise binding affinities (four-model consensus predictor, $pK_d$):

| pKd | I1 | I2 | Q3 | Q4 | S |
|---|---|---|---|---|---|
| **I1** | 2.79 | 3.75 | 4.52 | 8.16 | 3.09 |
| **I2** | 3.75 | 3.40 | 7.74 | 4.83 | 3.81 |
| **Q3** | 4.52 | 7.74 | 4.17 | 4.30 | 6.41 |
| **Q4** | 8.16 | 4.83 | 4.30 | 1.80 | 6.52 |
| **S** | 3.09 | 3.81 | 6.41 | 6.52 | 2.53 |

##### *NAND gate (Fig. 3C)*

Sequences and total concentrations:

| ID | Role | Sequence (N–C) | Length, aa | Total conc. (False / True), µM |
|---|---|---|---|---|
| **I1** | Input | KIASLKEQISALESENASLEWKISALES | 28 | 0 / 18.27 |
| **I2** | Input | EVASLQEAISALKSENASLEWEISALQSKVASLKS | 35 | 0 / 15.21 |
| **M1** | | EIASLESKISALKSQNASLKWKISALQS | 28 | 18.23 |
| **M2** | | KVASLKSKISALQSKNASLAWKISALKSEVASLQS | 35 | 14.41 |
| **Q1** | | QIASLESEISALESENASLKWEISALES | 28 | 9.92 |
| **S** | Output | LQSQISALKSQNASLEWKISALKS | 24 | 0.40 |

Consensus-predicted pairwise binding affinities (four-model consensus predictor, $pK_d$):

| pKd | I1 | I2 | M1 | M2 | Q1 | S |
|---|---|---|---|---|---|---|
| **I1** | 2.79 | 3.75 | 8.10 | 5.03 | 5.19 | 3.09 |
| **I2** | 3.75 | 3.40 | 4.00 | 8.88 | 4.52 | 3.81 |
| **M1** | 8.10 | 4.00 | 3.33 | 5.40 | 6.81 | 3.21 |
| **M2** | 5.03 | 8.88 | 5.40 | 4.50 | 7.28 | 3.24 |
| **Q1** | 5.19 | 4.52 | 6.81 | 7.28 | 3.86 | 6.46 |
| **S** | 3.09 | 3.81 | 3.21 | 3.24 | 6.46 | 2.53 |

##### *XOR gate (Fig. 3C)*

Sequences and total concentrations:

| ID | Role | Sequence (N–C) | Length, aa | Total conc. (False / True), µM |
|---|---|---|---|---|
| **I1** | Input | KIASLKEQISALESENASLEWKISALES | 28 | 0 / 20 |
| **I2** | Input | EVASLQEAISALKSENASLEWEISALQSKVASLKS | 35 | 0 / 19.37 |
| **M1** | | EIASLESKISALKSQNASLKWKISALQS | 28 | 12.06 |
| **M2** | | KVASLKSKISALQSKNASLAWKISALKSEVASLQS | 35 | 12.16 |
| **Q1** | | QIASLESEISALESENASLKWEISALES | 28 | 5.76 |
| **Q2** | | EIASLEKEISALAKKNASLKWQISALKS | 28 | 4.80 |
| **S** | Output | LQSQISALKSQNASLEWKISALKS | 24 | 0.40 |

Consensus-predicted pairwise binding affinities (four-model consensus predictor, $\mathrm{p}K_{\mathrm{d}}$):

| pKd | I1 | I2 | M1 | M2 | Q1 | Q2 | S |
|---|---|---|---|---|---|---|---|
| **I1** | 2.79 | 3.75 | 8.10 | 5.03 | 5.19 | 7.38 | 3.09 |
| **I2** | 3.75 | 3.40 | 4.00 | 8.88 | 4.52 | 7.96 | 3.81 |
| **M1** | 8.10 | 4.00 | 3.33 | 5.40 | 6.81 | 4.25 | 3.21 |
| **M2** | 5.03 | 8.88 | 5.40 | 4.50 | 7.28 | 4.70 | 3.24 |
| **Q1** | 5.19 | 4.52 | 6.81 | 7.28 | 3.86 | 5.07 | 6.46 |
| **Q2** | 7.38 | 7.96 | 4.25 | 4.70 | 5.07 | 2.91 | 6.22 |
| **S** | 3.09 | 3.81 | 3.21 | 3.24 | 6.46 | 6.22 | 2.53 |

##### *XNOR gate (Fig. 3C)*

Sequences and total concentrations:

| ID | Role | Sequence (N–C) | Length, aa | Total conc. (False / True), µM |
|---|---|---|---|---|
| **I1** | Input | KIASLKEQISALESENASLEWKISALES | 28 | 0 / 20 |
| **I2** | Input | EVASLQEAISALKSENASLEWEISALQSKVASLKS | 35 | 0 / 20 |
| **M3** | | EIASLESKISALKSQNASLKWKISALKS | 28 | 8.70 |
| **M4** | | KVASLKSQISALASQNASLKWKISALKSQVASLES | 35 | 11.44 |
| **Q3** | | QVASLKKEISALQSKNASLKWEISALAS | 28 | 4.72 |
| **Q4** | | EVASLEEKISALQSKNASLKWEISALES | 28 | 7.66 |
| **S** | Output | LQSQISALKSQNASLEWKISALKS | 24 | 0.40 |

Consensus-predicted pairwise binding affinities (four-model consensus predictor, $\mathrm{p}K_{\mathrm{d}}$):

| pKd | I1 | I2 | M3 | M4 | Q3 | Q4 | S |
|---|---|---|---|---|---|---|---|
| **I1** | 2.79 | 3.75 | 8.12 | 4.11 | 4.52 | 8.16 | 3.09 |
| **I2** | 3.75 | 3.40 | 4.98 | 8.13 | 7.74 | 4.83 | 3.81 |
| **M3** | 8.12 | 4.98 | 3.21 | 5.55 | 7.35 | 5.09 | 3.16 |
| **M4** | 4.11 | 8.13 | 5.55 | 2.90 | 4.69 | 7.62 | 2.54 |
| **Q3** | 4.52 | 7.74 | 7.35 | 4.69 | 4.17 | 4.30 | 6.41 |
| **Q4** | 8.16 | 4.83 | 5.09 | 7.62 | 4.30 | 1.80 | 6.52 |
| **S** | 3.09 | 3.81 | 3.16 | 2.54 | 6.41 | 6.52 | 2.53 |

##### *IMPLY_I1 (Fig. 3D)*

Sequences and total concentrations:

| ID | Role | Sequence (N–C) | Length, aa | Total conc. (False / True), µM |
|---|---|---|---|---|
| **I1** | Input | KIASLKEQISALESENASLEWKISALES | 28 | 0 / 20 |
| **I2** | Input | EVASLQEAISALKSENASLEWEISALQSKVASLKS | 35 | 0 / 18.27 |
| **M3** | | EIASLESKISALKSQNASLKWKISALKS | 28 | 18.08 |
| **Q3** | | QVASLKKEISALQSKNASLKWEISALAS | 28 | 13.08 |
| **S** | Output | LQSQISALKSQNASLEWKISALKS | 24 | 0.40 |

Consensus-predicted pairwise binding affinities (four-model consensus predictor, $pK_d$):

| pKd | I1 | I2 | M3 | Q3 | S |
|---|---|---|---|---|---|
| **I1** | 2.79 | 3.75 | 8.12 | 4.52 | 3.09 |
| **I2** | 3.75 | 3.40 | 4.98 | 7.74 | 3.81 |
| **M3** | 8.12 | 4.98 | 3.21 | 7.35 | 3.16 |
| **Q3** | 4.52 | 7.74 | 7.35 | 4.17 | 6.41 |
| **S** | 3.09 | 3.81 | 3.16 | 6.41 | 2.53 |

##### *NIMPLY_I1 (Fig. 3D)*

Sequences and total concentrations:

| ID | Role | Sequence (N–C) | Length, aa | Total conc. (False / True), µM |
|---|---|---|---|---|
| **I1** | Input | KIASLKEQISALESENASLEWKISALES | 28 | 0 / 20 |
| **I2** | Input | EVASLQEAISALKSENASLEWEISALQSKVASLKS | 35 | 0 / 11.07 |
| **M** | | KVASLKSQISALKSKNASLKWQISALKSEVASLES | 35 | 9.54 |
| **Qa** | | AIASLEKKISALQKKNASLKWEISALES | 28 | 13.02 |
| **Qb** | | QVASLESEISALESKNASLEWEISALQS | 28 | 5.53 |
| **S** | Output | LQSQISALKSQNASLEWKISALKS | 24 | 0.40 |

Consensus-predicted pairwise binding affinities (four-model consensus predictor, $pK_d$):

| pKd | I1 | I2 | M | Qa | Qb | S |
|---|---|---|---|---|---|---|
| **I1** | 2.79 | 3.75 | 4.40 | 7.85 | 3.86 | 3.09 |
| **I2** | 3.75 | 3.40 | 9.64 | 4.69 | 4.69 | 3.81 |
| **M** | 4.40 | 9.64 | 2.69 | 4.67 | 7.76 | 4.35 |
| **Qa** | 7.85 | 4.69 | 4.67 | 3.37 | 4.12 | 6.54 |
| **Qb** | 3.86 | 4.69 | 7.76 | 4.12 | 3.63 | 6.61 |
| **S** | 3.09 | 3.81 | 4.35 | 6.54 | 6.61 | 2.53 |

##### *IMPLY_I2 (Fig. 3D)*

Sequences and total concentrations:

| ID | Role | Sequence (N–C) | Length, aa | Total conc. (False / True), µM |
| --- | --- | --- | --- | --- |
| **I1** | Input | KIASLKEQISALESENASLEWKISALES | 28 | 0 / 20 |
| **I2** | Input | EVASLQEAISALKSENASLEWEISALQSKVASLKS | 35 | 0 / 20 |
| **M4** | | KVASLKSQISALASQNASLKWKISALKSQVASLES | 35 | 17.92 |
| **Q4** | | EVASLEEKISALQSKNASLKWEISALES | 28 | 14.03 |
| **S** | Output | LQSQISALKSQNASLEWKISALKS | 24 | 0.40 |

Consensus-predicted pairwise binding affinities (four-model consensus predictor, $pK_d$):

| pKd | I1 | I2 | M4 | Q4 | S |
| --- | --- | --- | --- | --- | --- |
| **I1** | 2.79 | 3.75 | 4.11 | 8.16 | 3.09 |
| **I2** | 3.75 | 3.40 | 8.13 | 4.83 | 3.81 |
| **M4** | 4.11 | 8.13 | 2.90 | 7.62 | 2.54 |
| **Q4** | 8.16 | 4.83 | 7.62 | 1.80 | 6.52 |
| **S** | 3.09 | 3.81 | 2.54 | 6.52 | 2.53 |

##### *NIMPLY_I2 (Fig. 3D)*

Sequences and total concentrations:

| ID | Role | Sequence (N–C) | Length, aa | Total conc. (False / True), µM |
| --- | --- | --- | --- | --- |
| **I2** | Input | EVASLQEAISALKSENASLEWEISALQSKVASLKS | 35 | 0 / 19.24 |
| **I1** | Input | KIASLKEQISALESENASLEWKISALES | 28 | 0 / 20 |
| **M** | | EIASLESKISALKSKNASLKWKISALQS | 28 | 17.47 |
| **Qa** | | QVASLQKEISALEKKNASLQWQISALKS | 28 | 15.35 |
| **Qb** | | KVASLQSEISALESENASLKWEISALES | 28 | 13.18 |
| **S** | Output | LQSQISALKSQNASLEWKISALKS | 24 | 0.40 |

Consensus-predicted pairwise binding affinities (four-model consensus predictor, $pK_d$):

| pKd | I2 | I1 | M | Qa | Qb | S |
| --- | --- | --- | --- | --- | --- | --- |
| **I2** | 3.40 | 3.75 | 5.00 | 7.53 | 5.01 | 3.81 |
| **I1** | 3.75 | 2.79 | 8.74 | 4.42 | 4.22 | 3.09 |
| **M** | 5.00 | 8.74 | 4.00 | 4.74 | 7.25 | 4.44 |
| **Qa** | 7.53 | 4.42 | 4.74 | 4.59 | 4.32 | 6.01 |
| **Qb** | 5.01 | 4.22 | 7.25 | 4.32 | 4.50 | 6.20 |
| **S** | 3.81 | 3.09 | 4.44 | 6.01 | 6.20 | 2.53 |

##### *NIMPLY gate (4 peptides; Supplementary Fig. 1)*

Sequences and total concentrations:

| ID | Role | Sequence (N–C) | Length, aa | Total conc. (False / True), µM |
|---|---|---|---|---|
| **I1** | Input | EVASLEKEISALESENASLEWEISALESKVASLQS | 35 | 0 / 10 |
| **I2** | Input | KVASLKEKISALKSQNASLKWQISALKSKVASLAS | 35 | 0 / 10 |
| **Q** | | QVASLKSQISALASKNASLKWKISALKS | 28 | 4.23 |
| **S** | Output | LQSKVSALKSENASLEWEISALES | 24 | 0.40 |

Consensus-predicted pairwise binding affinities (four-model consensus predictor, $\mathrm{p}K_{\mathrm{d}}$):

| pKd | I1 | I2 | Q | S |
|---|---|---|---|---|
| **I1** | 2.31 | 9.80 | 8.23 | 2.38 |
| **I2** | 9.80 | 3.13 | 3.47 | 4.45 |
| **Q** | 8.23 | 3.47 | 2.62 | 6.88 |
| **S** | 2.38 | 4.45 | 6.88 | 0.66 |

##### *XOR gate (4 peptides; Supplementary Fig. 1)*

Sequences and total concentrations:

| ID | Role | Sequence (N–C) | Length, aa | Total conc. (False / True), µM |
|---|---|---|---|---|
| **I1** | Input | EVASLKSEISALESKNASLKWEISALESEVASLES | 35 | 0 / 12 |
| **I2** | Input | KVASLKSKISALKSENASLEWKISALKSKVASLKS | 35 | 0 / 12 |
| **Q** | | EIASLESKISALQSKNASLKWKISALKS | 28 | 4.77 |
| **S** | Output | LQSQVSALESENASLEWEISALAS | 24 | 0.50 |

Consensus-predicted pairwise binding affinities (four-model consensus predictor, $\mathrm{p}K_{\mathrm{d}}$):

| pKd | I1 | I2 | Q | S |
|---|---|---|---|---|
| **I1** | 3.38 | 11.30 | 7.00 | 2.89 |
| **I2** | 11.30 | 3.53 | 7.19 | 2.91 |
| **Q** | 7.00 | 7.19 | 3.97 | 6.21 |
| **S** | 2.89 | 2.91 | 6.21 | 1.54 |

##### *XNOR gate (5 peptides; Supplementary Fig. 1)*

Sequences and total concentrations:

| ID | Role | Sequence (N–C) | Length, aa | Total conc. (False / True), µM |
| --- | --- | --- | --- | --- |
| **I1** | Input | EIASLESENSALESEIASLEWKISALKSQIASLKS | 35 | 0 / 10 |
| **I2** | Input | KIASLQEANSALKSQIASLKWEISALESEIASLES | 35 | 0 / 10 |
| **M** | | KIASLKEKNSALKSQIASLQWKISALKSQIASLKS | 35 | 6.00 |
| **Q** | | EIASLESENSALESANASLQWEISALES | 28 | 2.75 |
| **S** | Output | KIASLQSQNSALKSQNASLQWKISALKS | 28 | 0.30 |

Consensus-predicted pairwise binding affinities (four-model consensus predictor, $\mathrm{p}K_\mathrm{d}$):

| pKd | I1 | I2 | M | Q | S |
| --- | --- | --- | --- | --- | --- |
| **I1** | 4.48 | 11.99 | 8.56 | 2.00 | 4.08 |
| **I2** | 11.99 | 4.56 | 8.30 | 3.64 | 4.18 |
| **M** | 8.56 | 8.30 | 4.49 | 7.23 | 2.06 |
| **Q** | 2.00 | 3.64 | 7.23 | -0.01 | 6.26 |
| **S** | 4.08 | 4.18 | 2.06 | 6.26 | 2.88 |

#### Nonlinear 2D decision boundaries and Banana benchmark (Figs. 4 and 5)

Inputs (*I1* and *I2*) vary continuously over the listed range (nM); all other peptides are held at fixed total concentrations across the input grid. For the 2D decision boundaries (Fig. 4B–F), *S* is the output reporter peptide; for the Banana benchmark classifier (Fig. 5B), *S1* (Class +1) and *S2* (Class −1) are the two competing output reporter peptides.

##### *Quadratic boundary (Fig. 4B)*

Sequences and total concentrations:

| ID | Role | Sequence (N–C) | Length, aa | Conc. / range, nM |
|---|---|---|---|---|
| **I1** | Input | KIASLKKEISALQKANASLKWEISALES | 28 | 0–2000 |
| **I2** | Input | EVASLQSQISALESENASLEWQISALES | 28 | 0–2000 |
| **S** | Output | QIASLESEISALQSQNASLEWEISALES | 28 | 2357.04 |
| **B** | | QIASLESEISALESENASLEWKISALKS | 28 | 1198.38 |
| **C** | | KVASLQSKISALKSQNASLKWKISALKS | 28 | 2690.40 |

Consensus-predicted pairwise binding affinities (four-model consensus predictor, $pK_d$):

| pKd | I1 | I2 | S | B | C |
|---|---|---|---|---|---|
| **I1** | 3.54006586 | 4.59410562 | 4.82166535 | 7.41642098 | 7.07080562 |
| **I2** | 4.59410562 | 3.45975595 | 3.45225907 | 3.48245774 | 6.05107114 |
| **S** | 4.82166535 | 3.45225907 | 3.77546877 | 4.98858353 | 7.49905000 |
| **B** | 7.41642098 | 3.48245774 | 4.98858353 | 2.28775579 | 7.15419814 |
| **C** | 7.07080562 | 6.05107114 | 7.49905000 | 7.15419814 | 3.45365903 |

##### *Diagonal bandpass boundary (Fig. 4C)*

Sequences and total concentrations:

| ID | Role | Sequence (N–C) | Length, aa | Conc. / range, nM |
| --- | --- | --- | --- | --- |
| **I1** | Input | AIASLEKEISALQSKNASLKWAISALKS | 28 | 0–3000 |
| **I2** | Input | QIASLQSQISALKSQNASLEWEISALES | 28 | 0–3000 |
| **S** | Output | KIASLQSKISALKSENASLKWAISALKS | 28 | 1090.69 |
| **B** | | QIASLESEISALKSENASLEWEISALES | 28 | 1127.29 |
| **C** | | QIASLEKEISALQSKNASLQWKISALKS | 28 | 1891.39 |

Consensus-predicted pairwise binding affinities (four-model consensus predictor, $pK_d$):

| pKd | I1 | I2 | S | B | C |
| --- | --- | --- | --- | --- | --- |
| **I1** | 3.78997919 | 7.23678165 | 6.11251272 | 7.92352767 | 4.06061995 |
| **I2** | 7.23678165 | 2.63572427 | 4.03009585 | 3.62052042 | 7.99084827 |
| **S** | 6.11251272 | 4.03009585 | 4.30440240 | 6.48898041 | 5.60921314 |
| **B** | 7.92352767 | 3.62052042 | 6.48898041 | 3.82548127 | 7.55201937 |
| **C** | 4.06061995 | 7.99084827 | 5.60921314 | 7.55201937 | 3.83975441 |

##### *Circular arc boundary (Fig. 4D)*

Sequences and total concentrations:

| ID | Role | Sequence (N–C) | Length, aa | Conc. / range, nM |
|---|---|---|---|---|
| **I1** | Input | EIASLAKAISALKKENASLEWKISALKS | 28 | 0–1000 |
| **I2** | Input | KVASLKSEISALESENASLEWAISALAS | 28 | 0–1000 |
| **S** | Output | QIASLESEISALKSQNASLEWEISALES | 28 | 1533.23 |
| **B** | | EVASLEKKISALKSKNASLKWEISALAS | 28 | 549.78 |
| **C** | | QIASLKSEISALESKNASLKWKISALKS | 28 | 1792.81 |
| **D** | | AIASLASEISALESKNASLKWEISALES | 28 | 574.68 |

Consensus-predicted pairwise binding affinities (four-model consensus predictor, $\mathrm{p}K_\mathrm{d}$):

| pKd | I1 | I2 | S | B | C | D |
|---|---|---|---|---|---|---|
| **I1** | 3.51464819 | 3.64320419 | 4.66317697 | 4.93955105 | 7.11584649 | 7.62165584 |
| **I2** | 3.64320419 | 1.40807589 | 4.39351393 | 7.57410097 | 4.47805286 | 3.66953949 |
| **S** | 4.66317697 | 4.39351393 | 4.25831144 | 4.35866951 | 7.56522766 | 4.69023290 |
| **B** | 4.93955105 | 7.57410097 | 4.35866951 | 2.36770051 | 7.16733321 | 4.22160117 |
| **C** | 7.11584649 | 4.47805286 | 7.56522766 | 7.16733321 | 4.33625808 | 4.84045097 |
| **D** | 7.62165584 | 3.66953949 | 4.69023290 | 4.22160117 | 4.84045097 | 2.26358700 |

##### *Angular boundary (Fig. 4E)*

Sequences and total concentrations:

| ID | Role | Sequence (N–C) | Length, aa | Conc. / range, nM |
|---|---|---|---|---|
| **I1** | Input | QIASLAKEISALESKNASLKWQISALKS | 28 | 0–3000 |
| **I2** | Input | EVASLEKKISALKKKNASLQWQISALES | 28 | 0–3000 |
| **S** | Output | QIASLEKKISALESKNASLKWQISALAS | 28 | 1026.89 |
| **C** | | EVASLKEKISALKSQNASLEWEISALES | 28 | 3220.99 |
| **E** | | KIASLKKEISALESKNASLEWKISALAS | 28 | 3063.88 |

Consensus-predicted pairwise binding affinities (four-model consensus predictor, $pK_d$):

| pKd | I1 | I2 | S | C | E |
|---|---|---|---|---|---|
| **I1** | 2.23605279 | 4.17373647 | 2.62050532 | 7.37146921 | 4.30693727 |
| **I2** | 4.17373647 | 2.27978594 | 2.54914049 | 4.45469321 | 7.70649709 |
| **S** | 2.62050532 | 2.54914049 | 3.06474965 | 5.70059634 | 5.94760409 |
| **C** | 7.37146921 | 4.45469321 | 5.70059634 | 4.19390504 | 7.53022504 |
| **E** | 4.30693727 | 7.70649709 | 5.94760409 | 7.53022504 | 4.33771776 |

##### ***Closed circular boundary (Fig. 4F)***

Sequences and total concentrations:

| ID | Role | Sequence (N–C) | Length, aa | Conc. / range, nM |
|---|---|---|---|---|
| **I1** | Input | AIASLKSQISALQSANASLKW<br>KISALKS | 28 | 0–3000 |
| **I2** | Input | KVASLKKQISALKSQNASLEW<br>EISALQS | 28 | 0–3000 |
| **S** | Output | KVASLKSKISALKSQNASLAW<br>QISALKS | 28 | 5861.28 |
| **B** | | EIASLEEKISALKSQNASLKW<br>EISALES | 28 | 1753.29 |
| **C** | | QIASLESEISALESENASLEW<br>EISALKS | 28 | 5904.27 |
| **D** | | EVASLESKISALQSKNASLKW<br>QISALKS | 28 | 1291.20 |

Consensus-predicted pairwise binding affinities (four-model consensus predictor, $pK_d$):

| pKd | I1 | I2 | S | B | C | D |
|---|---|---|---|---|---|---|
| **I1** | 2.51498663 | 3.57528861 | 2.65279063 | 7.79239021 | 6.71708448 | 4.28427347 |
| **I2** | 3.57528861 | 1.67656288 | 2.98833715 | 4.58630282 | 6.20245966 | 7.66086839 |
| **S** | 2.65279063 | 2.98833715 | 1.76910666 | 4.65127646 | 7.44448065 | 5.03472342 |
| **B** | 7.79239021 | 4.58630282 | 4.65127646 | 2.50962186 | 6.36263287 | 3.71935343 |
| **C** | 6.71708448 | 6.20245966 | 7.44448065 | 6.36263287 | 4.19725629 | 6.87772177 |
| **D** | 4.28427347 | 7.66086839 | 5.03472342 | 3.71935343 | 6.87772177 | 1.62605644 |

##### ***Banana benchmark classifier (Fig. 5B)***

Sequences and total concentrations:

| ID | Role | Sequence (N–C) | Length, aa | Conc. / range, nM |
|---|---|---|---|---|
| **I1** | Input | QVASLEKAISALKKENASLKWEISALESKVASLKS | 35 | 0–1600 |
| **I2** | Input | EIASLESENSALESKNASLKWEISALKS | 28 | 0–1600 |
| **S1** | Output (+1) | EVASLKEEISALESKNASLQWQISALAS | 28 | 287.83989200 |
| **S2** | Output (−1) | KVASLEEEISALESKNASLAWQISALQS | 28 | 148.12756017 |
| **C** | | KVASLKKKISALKSENASLAWEISALKSEVASLES | 35 | 2176.57913854 |
| **D** | | QVASLEKEISALQSKNASLKWKISALKSQVASLES | 35 | 785.26403741 |
| **E** | | EVASLQKKISALQKKNASLQWEISALQS | 28 | 1934.02758200 |
| **H** | | KIASLKEKNSALKSKNASLQWKISALKS | 28 | 1786.31449094 |

Consensus-predicted pairwise binding affinities (four-model consensus predictor, $\mathrm{p}K_{\mathrm{d}}$):

| pKd | I1 | I2 | S1 | S2 | C | D | E | H |
|---|---|---|---|---|---|---|---|---|
| **I1** | 3.9936633941 | 4.5520960662 | 3.8413489843 | 4.1894354561 | 6.9358586414 | 8.4780571952 | 3.5039829443 | 3.3225842566 |
| **I2** | 4.5520960662 | 3.3368125259 | 1.3398600703 | 1.7650094205 | 7.3085029596 | 2.4503214934 | 3.8296623276 | 7.2967937958 |
| **S1** | 3.8413489843 | 1.3398600703 | 3.9800192266 | 1.6573591573 | 5.9354821229 | 2.6540334712 | 5.9059810696 | 3.8845923101 |
| **S2** | 4.1894354561 | 1.7650094205 | 1.6573591573 | 3.1512954364 | 5.2141643514 | 3.1999293435 | 3.9028835718 | 3.1570806680 |
| **C** | 6.9358586414 | 7.3085029596 | 5.9354821229 | 5.2141643514 | 4.2222124180 | 6.5828151249 | 6.3480649059 | 2.5990387290 |
| **D** | 8.4780571952 | 2.4503214934 | 2.6540334712 | 3.1999293435 | 6.5828151249 | 3.5856053522 | 4.6324965928 | 2.9772215095 |
| **E** | 3.5039829443 | 3.8296623276 | 5.9059810696 | 3.9028835718 | 6.3480649059 | 4.6324965928 | 4.5089305058 | 3.8874777612 |
| **H** | 3.3225842566 | 7.2967937958 | 3.8845923101 | 3.1570806680 | 2.5990387290 | 2.9772215095 | 3.8874777612 | 2.5351622405 |
